# Identification of bacterial defenses against RNA phages via prevention of viral genome injection

**DOI:** 10.64898/2026.12.21.775888

**Authors:** Senén D. Mendoza, Gabriela E. Mariangel, Michael T. Laub

## Abstract

Bacteriophages are ubiquitous molecular parasites that infect bacteria. In recent years, hundreds of anti-phage defense systems have been identified, but most are specific to, or have only been tested against, double-stranded DNA phages, despite the prevalence of RNA phages^1–3^. To identify defenses against RNA phages, we first constructed a plasmid library of genomic DNA from 72 genetically diverse *Escherichia coli* strains in a strain harboring an F plasmid, which produces the conjugative pilus used as a receptor by many RNA phages. To prevent selection for known pilus repressors, we built an optimized strain background with a FinOP-insensitive TraJ transcriptional activator. We selected for genes that protect *E. coli* from the RNA phages MS2 and Qβ, leading to the identification of six, previously unknown single-protein systems, including a predicted ADP-ribosyltransferase and papain-like cysteine protease. Each of the six systems provides potent defense against a panel of ssRNA, ssDNA, and dsDNA pilus-dependent phages by inhibiting phage adsorption. The defense genes did not disturb expression of *tra* transcripts or proteins comprising the conjugative pilus, but extracellular, elongated pili were not elaborated suggesting that defense arises from post-translational inhibition of pilus assembly. Altogether, our work reveals previously unknown anti-phage defense systems and establishes a robust screening platform for further identifying defenses against RNA phages.

## Introduction

There has been an explosion in the discovery of anti-phage defense systems in recent years. Most of the systems identified are active against dsDNA phages and some ssDNA phages^4–6^. However, bacteria are often infected with RNA phages as well. Indeed, recent efforts in metatranscriptomics indicate that RNA phages are ubiquitous parasites of bacteria; RNA phages typically encode an RNA-dependent RNA polymerase (RdRp) and sequencing efforts have identified around 10,000 unique prokaryotic RdRps in at least 5 distinct clades, including those from ssRNA and dsRNA phages^1,3^. Additionally, viroid-like cccRNAs and circular RNA Obelisks have also been identified in bacteria and CRISPR-Cas spacers targeting them have been reported^7^.

Some mechanisms to restrict RNA phages have been described. For instance, type III CRISPR spacers targeting phage RdRps^8^ have been discovered implying that these CRISPR systems have adapted to RNA phages. Artificially programmed type VI CRISPR systems using the RNA-targeting Cas13 provide defense against RNA phages^9^, but naturally-occuring type VI spacers mapping to RNA phages have not been documented. Beyond CRISPR, bacterial NACHT proteins^10^ and the RNase ApeA were each shown to provide defense against some RNA phages^10–12^. A recent screen in *P. aeruginosa* identified six additional candidate systems, including ZwsA, which was shown to be an RNase active against the RNA phage PP7^13^. These prior studies suggest that many more mechanisms of defense against RNA phages remain to be found.

To date, only one systematic screen for defenses against RNA phages has been reported^13^, which used the induced expression of phage in cells rather than viral infection. The broad lack of screens for defenses against RNA phages is due to substantial technical challenges. Because ssRNA phages use pili for genome injection and the proteins necessary for pilus assembly are expressed at low levels, it is difficult to ensure uniform infection and strong selective pressure on a library. Additionally, pilus expression is strongly repressed by factors like FinO^14^ which can lead to selection for such factors instead of *bona fide* defense systems.

*Fiersviridae* is a family of pilus-dependent phages (PDPs) with positive sense (+) ssRNA genomes ranging from ∼3.3 to 4.6 kilobases (kb) in length. Recent metagenomic sequence analyses categorized the broad diversity of *fiersviridae* RdRps into 828 clusters, delineated by an 80% pairwise amino acid threshold^15^. *The Fiersviridae* family includes MS2 and Qβ, the most well known and well studied RNA phages^16^. MS2, which infects *E. coli*, was the first fully sequenced genome because of its small size (∼3.6 kb)^17^, and is a model for studying translation and capsid assembly.^18,19^ Studies of Fiersviruses have led to powerful reagents and technologies, including the MS2 hairpin used to tag and localize heterologous RNA^20^, the Qβ RNA-dependent RNA polymerase (RdRp)^21^, and virus-like particles (VLPs)^22^.

MS2 phage particles contain positive-sense ssRNA, coated by a nearly icosahedral capsid composed of coat protein (CP) dimers and one copy of maturation protein (MP)^23,24^. The MP binds viral RNA and protrudes through the capsid to the exterior,^18,25–28^ where it binds the side of host F pilus to initiate infection. Upon pilus retraction^29^ the MP and viral RNA traffic into host cytoplasm^30^, though the molecular basis for genome injection remains unclear. Injected ssRNA immediately serves as a template for translation of CP, RdRp, and MP. The RdRp holoenzyme replicates the (+)ssRNA genome into negative sense ssRNA, which templates synthesis of progeny genomes^21^. Progeny virions assemble spontaneously via MP and CP dimer binding (+)ssRNA stem loops^27,31^. Once the single lysis gene product accumulates, it mediates autolysis and release of virions^32^.

MS2 and related *E. coli* RNA phages inject their RNA via the F pilus, a conjugative apparatus that is part of a type 4 secretion system (T4SS)^33^. T4SSs include a large assembly spanning both membranes of Gram-negative bacteria, including both an inner membrane complex and an outer membrane complex^34^. The hexameric ATPase TraC regulates assembly of the mature TraA pilin into a right handed helical 1:1 assembly with phosphotidylglycerol to form the extended pilus that extrudes through the outer membrane complex into the cell exterior^35,36^. The type 4 coupling protein TraD is embedded in the inner membrane and couples transfer DNA (T-DNA) with the T4SS for secretion to recipient cells^37^. T-DNA is formed from circular, supercoiled dsDNA plasmid into ssDNA covalently bound to the relaxase TraI, part of the multiprotein assembly relaxosome^38^.

To identify genes that provide defense against RNA phages, we used RNA phages MS2 and Qβ to infect *E. coli* cells harboring an F plasmid and a plasmid library built from the genomic DNA of 72 diverse *E. coli* strains. For clones that provided defense, we then identified the genetic elements sufficient for defense, revealing 6 previously unknown, independent defenses. Characterization of these systems indicated that, despite having vastly different predicted molecular activities, each interrupts infection by preventing the injection of viral RNA via the T4SS, but without disrupting Tra protein production. Collectively, our results indicate that post-translational inhibition of the F plasmid’s T4SS and conjugative pilus represents a potent and common mechanism of evading RNA phage predation in *E. coli*.

## Results

### A functional selection for previously unknown defenses against RNA phages

To identify genes and operons in *E. coli* that protect cells from RNA phages, we constructed a plasmid library of genomic DNA from 72 diverse strains of *E. coli* with an average insert size of ∼6 kb (Figure S1). Note that this library is distinct from a fosmid library previously built from the same set of *E. coli* strains^6^; here, we needed a library that could be introduced into an RNA phage-sensitive *E. coli* K-12 strain containing a selectable F plasmid that produces a conjugative pilus. The library was then infected with RNA phages MS2 and Qβ in both liquid and solid media (Figure 1A, S2). Optimized selection conditions required addition of 0.1% glucose and 10 mM CaCl_2_ (Figure S3B), which likely improve receptor expression and viral replication^39^. For selections on solid media, we followed the ’tab’ screening approach developed previously, which enables the identification of both direct immunity and abortive infection systems^6,40^. The latter function such that an infected cell stops growing or dies to prevent phages from infecting other, uninfected members of the population. These systems can only be identified at intermediate phage concentrations (see Methods) where individual clones grow into micro-colonies before first encountering a phage; the presence of an abortive infection system then prevents the phage from sweeping through and eradicating the clone.

**Fig. 1.**
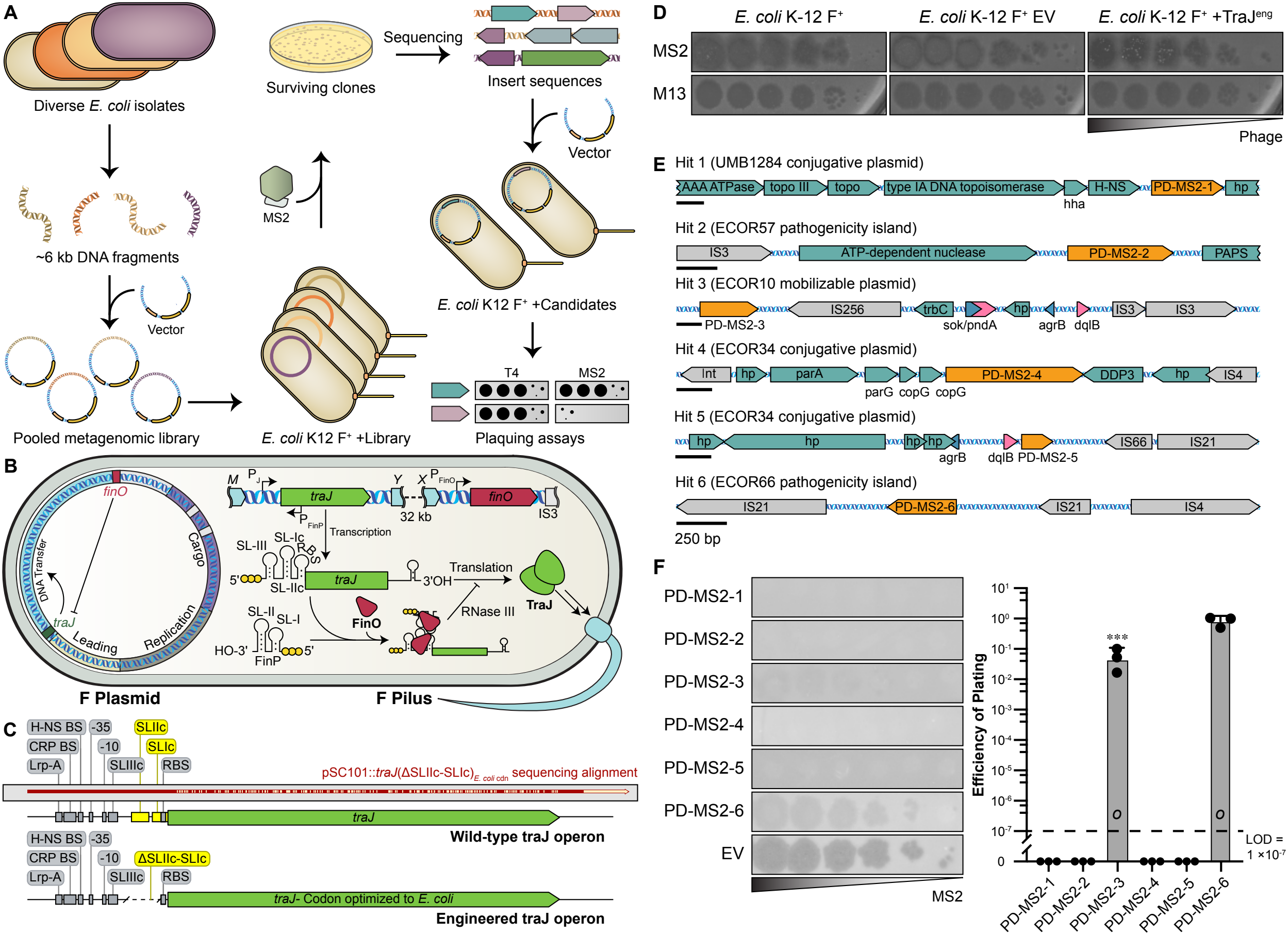
Selection for bacterial defenses against RNA phages. **a**, A plasmid library of random ∼6 kb fragments of DNA from 72 *E. coli* strains was generated and introduced into an *E. coli* K12 F^+^ background engineered to produce F pili independently of known repressor FinOP. The library was infected with RNA phage MS2 in 6 distinct selections and survivors were isolated, their library plasmids purified, sequenced, and subcloned into a fresh background. Candidate defense hits were validated by plaquing assays with RNA phage MS2. **b**, Schematic of of F pilus *tra* operon regulatory circuit. Expression of *tra* genes depends on transcriptional activator TraJ. The *traJ* gene encodes antisense RNA FinP, which is transcribed from an antidirectional promoter in the *traJ* gene body. The distally encoded FinO protein is an RNA chaperone that stabilizes *finP* RNA and *finP* hybridization to the 5ʹ UTR of *traJ*. FinOP binding to *traJ* mRNA leads to RNase III-mediated degradation of the mRNA, preventing TraJ production and repressing pilus expression. **c**, An engineered *traJ* allele is resistant to repression by both intrinsic and exogenous FinOP. Engineered *traJ* is codon optimized for expression in *E. coli*, which alters codon usage and ablates the FinP promoter. Additionally, stem loops I and II in the *traJ* 5ʹ UTR were deleted, preventing hybridization to exogenous sources of *finP* RNA. Engineered TraJ was produced from its native promoter on a low copy number plasmid. **d**, Tenfold dilutions of phages MS2 and M13 on lawns of *E. coli* K12 F^+^ with no additional plasmids (left), empty expression vector (middle), and engineered *traJ* (right). Engineered TraJ prevents bacterial growth in phage MS2 clearings, making them more translucent. Visible colonies represent F pilus mutants. **e**, Six validated defensive plasmid inserts selected against MS2. Hit source strain and type noted in parentheses. ORFs annotated by highest scoring BLASTp hit. Novel defense genes identified in downstream experiments named PD-MS2-1 through PD-MS2-6 all had homology only to “hypothetical proteins” in BLASTp and are annotated as orange ORFs. Gray ORFs denote transposon elements, teal ORFs denote uncharacterized proteins, green elements denote antitoxins and magenta ORFs denote toxins of predicted type I T-A systems. **f**, Defensive ORFs identified in **e** subcloned into plasmids, introduced into fresh *E. coli* K12 F^+^ and tested for defensive properties by plaquing assays with RNA phage MS2; represenative sample of three biological replicates (left). Efficiency of Plating (EOP) quantified and graphed (right). Opaque phenotype of phage clearings labeled as *o*. LOD: limit of detection; EOP = 1 × 10^-7^. Points below limit of detection represent no plaques detected, are graphed on x axis and do not carry quantitative values. PD-MS2-3 EOP statistical significance determined by paired, two-tailed Student’s t-test (P = 0.0007). n=3 biological replicates.

In initial selections, the most common hit was *finO*, which encodes a transcriptional repressor of the *tra* operon (Figure S3A)^14^. We identified 9 distinct *finO* homologs, featuring 88-100% pairwise amino acid sequence identity and coming from conjugative plasmids in their respective source strains. These clones likely lead to a cessation of pilus production, thereby preventing phage infection.

To avoid selection for *finO* clones, we modified *traJ*, the transcriptional activator of F pilus genes that is directly repressed by FinO and *finP* (Figure 1B). Our engineered variant of *traJ* was codon optimized for expression in *E. coli*, which ablates the antisense promoter that drives expression of the *finP* RNA, encoded in the *traJ* 5ʹ UTR, which can, together with FinO, suppress *traJ* expression (Figure 1C).

Additionally, we deleted the stem loops SLIc and SLIIc from the *traJ* 5ʹ UTR, which are necessary for hybridization to *finP* and for RNase III-mediated degradation^41^. This construct was introduced into a low-copy number expression vector under control of the native *traJ* promoter. We introduced this plasmid into the screening strain where it reduced bacterial growth within phage clearings, indicating an increase in F pilus expression (Figure 1D). We performed subsequent selections in this strain harboring an engineered FinOP-insensitive *traJ*, and did not again identify *finO*-encoding clones.

In total, we isolated 273 MS2-resistant clones from 6 distinct selections. From 40 unique library inserts, 22 mostly comprised regions identical to the MG1655 genome (cutoff at ≥85% sequence identity over >80% insert length), suggesting they were false positives or produced defense through a disruption of cellular physiology; these clones were not investigated further (Supplementary Table 1). One of the plasmids harbored the known system bNACHT02^10^, an indication that our selection was successful in identifying systems that antagonize RNA phages and was not investigated further. The remaining 17 plasmids contained inserts from other strains and were transformed into a fresh *E. coli* K-12 F^+^ background and tested for anti-phage defense in plaquing assays against the RNA phage MS2 (Figure S4). Ten of the plasmids prevented plaquing by MS2. Clones that defended against phage infection strongly ablated plaquing or produced opaque plaques (*o*, or opaque phenotype).

To identify the genes responsible for defense, we sequenced the inserts of the 10 plasmids confirmed to provide defense against MS2 independent of *traJ*. Sequences were aligned to source genomes and open reading frames were annotated using BLASTP and HHPred (Figure 1E, S5). Most of the inserts contained ORFs with a low %GC composition, a hallmark of many known defense genes^42^. 8 of 10 inserts originated from conjugative plasmids and 2 others originated in a Pap pilus-encoding pathogenicity island. Thus, all of the novel defense systems against RNA phages identified are found on mobile genetic elements. This is notable because the conjugative pilus receptor needed for infection by RNA phages is encoded on these conjugative plasmids, suggesting there is a strong genetic conflict between phages and conjugative plasmids.

To pinpoint the genetic elements on each insert that were sufficient for defense, we subcloned individual ORFs and operons from the verified plasmids and retested for defense via spotting assays (Figure 1F-G, Supplementary Table 2). In each case, we successfully identified a single ORF that was sufficient to defend against MS2 with either no detectable plaques or an opaque phenotype. Three of the newly discovered genes were represented on 2 distinct selected plasmids with near identical homology (Figure S5). In total, 6 previously unknown defensive systems (2 with 2 distinct homologs) were discovered.

Comparison of source sequences revealed novel markers of anti-RNA phage defense genes. A genetic locus found on conjugative plasmids downstream of genes encoding a conserved DNA topoisomerase, Hha, and H-NS variably encodes bNACHT02 or homologs of a system identified here. Also, AgrB-DqlB type I TA systems were found in close proximity to 3 of the new defense systems, though these TA systems did not provide defense against any tested phages. One hit also provided defense against T4 via a predicted RiboL PNPase which did not provide defense against RNA phages (Figure S6). Downstream of this new defense against T4 was an *apeA* gene, which also did not defend against RNA phages, although homologs of ApeA were recently found in *P. aeruginosa* to provide defense against RNA phages.

### Functional annotation of anti-RNA phage defense systems

Defense genes identified here were provisionally named “phage defense against MS2” and numbered in order of discovery, *e.g.*, PD-MS2-1. BLASTP analysis of each PD-MS2 protein produced alignments only to hypothetical protein sequences. Using HHPred we detected distant homology to a range of characterized proteins and to domains of unknown function or uncharacterized proteins (Figure 2A, Supplementary Table 3). We also generated structural models of each protein using AlphaFold3, though the smaller and mostly hydrophobic proteins failed to generate high confidence models (Figure S7, Supplementary Table 4). For those with high-ranking models, we used FoldSeek to identify resolved structures with predicted similarity (Supplementary Table 5), which largely matched the HHPred sequence-based homology predictions. Finally, we used DeepTMHMM and SignalP6.0 to identify possible lipoprotein secretion signals and transmembrane stretches (Supplementary Tables 5 and 6).

**Fig. 2.**
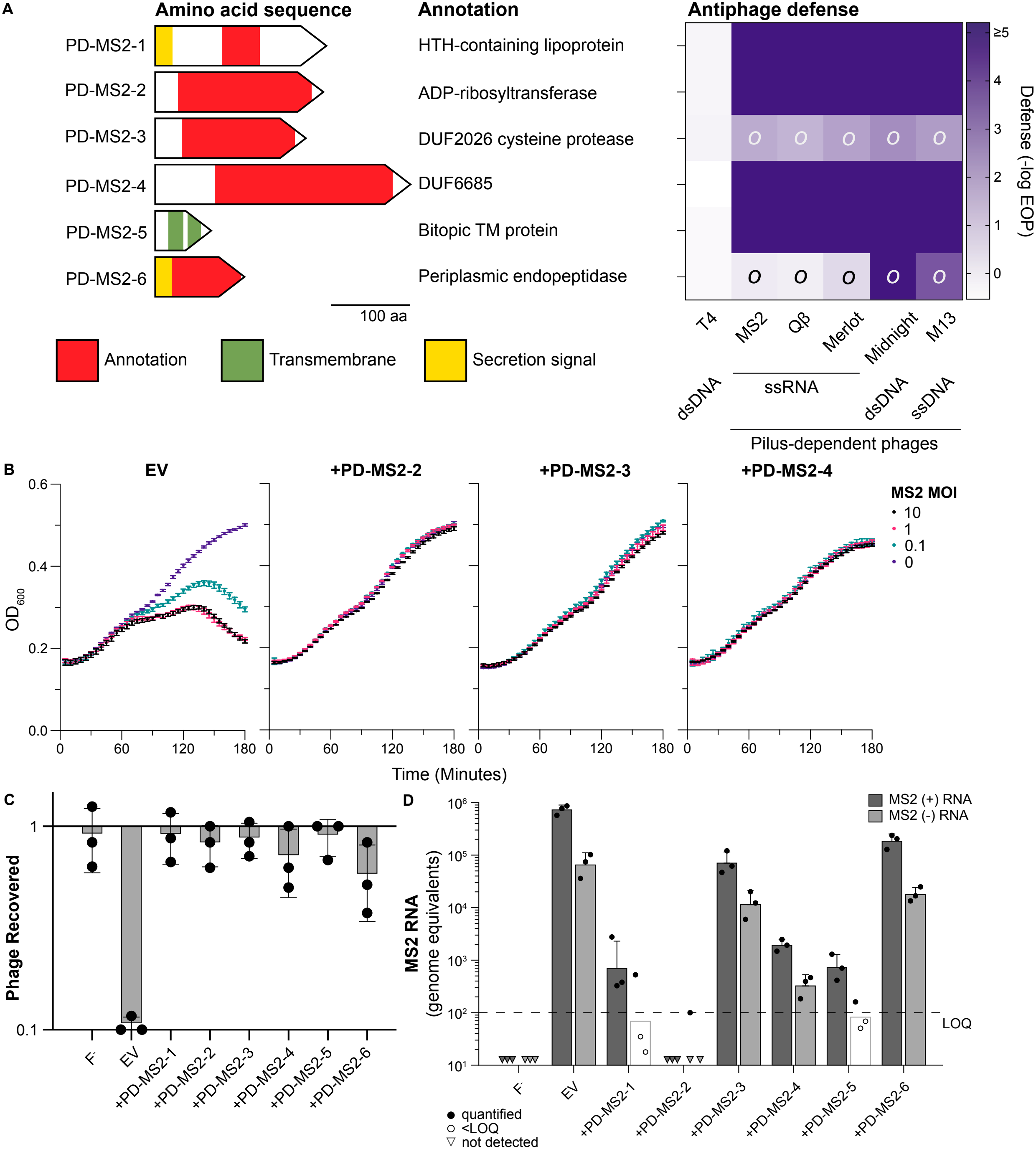
Effects of novel defense proteins on infection by RNA phage MS2. **a**, Left, identified novel defense proteins to scale (scale bar = 100 aa). Best HHPred predictions highlighted in red (≥95% probability). Secretion signals and transmembrane regions predicted at high confidence by SignalP6.0 and DeepTMHMM highlighted in yellow and green, respectively. Right, *E. coli* K12 F^+^ expressing defense systems were tested against a panel of phages with genome type and pilus-dependence labeled below. Defense was quantified as -log(EOP). Opaque phage clearings: *o*. Mean of 3 biological replicates. **b**, Bacterial growth in the presence of phage MS2 at MOIs of 0, 0.1, 1, and 10. Robust growth at all MOIs indicates direct defense mechanisms. n=3 technical triplicates. **c**, Mean adsorption of MS2 at MOI 0.01 on control (EV), pilus-free (F^-^), and F^+^, defense expressing *E. coli* K12 strains. Phage recovered calculated as Unadsorbed PFUs / Input PFUs. PFUs measured by plaquing assay with *E. coli* K12 F^+^ of input phage stock and PFUs present in supernatant after adsorption for 15 minutes at 37 °C. Error bars represent standard deviation of 3 biological replicates. **d**, Geometric mean of absolute quantification of (+) and (-) MS2 strands in control (EV), pilus-free (F^-^), and F^+^, defense expressing *E. coli* K12 strains infected with MS2 at MOI 0.1 for 20 minutes at 37 °C. Absolute quantification calculated using standard curves of 10-fold dilution series of MS2 DNA and sample Cp calculated using using standard-curve slope. LOQ: Limit of quantification, 100 copies; lowest linear value in standard curve. Solid points represent data quantified within linear range of standard curve, open points represent detected measurements extrapolated from linear range of standard curve. Upside down triangles represent no signal detected, are plotted at the floor, and carry no quantitative value. Error bars represent geometric SD. n=3 biological replicates.

Based on these analyses we annotated and made functional predictions for the six systems as follows (Figure 2A). PD-MS2-1 had a high confidence N-terminal secretion signal and short internal region predicted to form a helix-turn-helix, but otherwise limited functional predictions. PD-MS2-2 and PD-MS2-3 showed sequence and structural similarity to ADP-ribosyltransferases and cysteine proteases, respectively, and are further explored below. PD-MS2-4 did not have a predicted enzymatic function but showed strong similarity over most of its ORF to DUF6685 and is also explored below. PD-MS2-5 was the smallest hit at just 71 amino acids and was predicted to be a bitopic TM protein. PD-MS2-6 had an N-terminal secretion signal and homology to periplasmic endopeptidases.

### Defense results from a block to phage adsorption to F pili

For each of the PD-MS2 genes, we tested defense against a panel of phages including the ssRNA phages Qβ and Merlot, the ssDNA phage M13, and the dsDNA phage Midnight, all of which are pilus-dependent (Figure 2A). We also tested the classic lytic dsDNA phage T4, which is not pilus-dependent for infection. None of the PD-MS2 systems provided defense against T4, but all provided strong defense against the RNA phages MS2, Qβ, and Merlot as well as the dsDNA phage Midnight and ssDNA phage M13. Notably, all of the phages defended against by PD-MS2 systems are pilus-dependent phages, implicating the F pilus as a likely molecular target of these defense systems.

We focused our efforts on PD-MS2-2, an ADP-ribosyltransferase from strain ECOR57; PD-MS2-3, an SseI protease from strain ECOR10; and PD-MS2-4, harboring DUF6685 from strain ECOR34. To further characterize these systems, we examined the growth of bacterial cultures producing each system following infection with MS2 phage at a range of multiplicities of infections (MOIs). For each system, we observed almost complete defense at MOIs of 0.1, 1 and 10, with growth of the infected cultures nearly identical to that seen with no phage (Figure 2B). These results indicated that PD-MS2-2/3/4 each provide direct defense and are not abortive infection systems.

Because these PD-MS2 systems provided defense against all pilus-dependent phages tested (Figure 2A) and phage-dependent toxicitiy was not detected even at high MOIs (Figure 2B), we hypothesized that they each alter the F pilus to block phage adsorption and genome injection. To test this hypothesis, we performed adsorption assays and found severe reductions in the adsorption of phage MS2 to cells producing any of the PD-MS2 systems examined relative to an empty vector control strain (Figure 2C).

To test whether any MS2 adsorption results from extracellular interactions, *e.g.*, of adsorbed but pre-injected phages, or from injected and replicating MS2 RNA, we used strand specific RT-qPCR targeting the negative strand that is not found in virions, but is generated in infected cells^43^. Developing this assay required addressing several major technical hurdles: first, self-hybridized 3’ OH ends readily prime reverse transcription independent of strand-specific primers, a phenomenon known as self-priming^43^.

Additionally, MS2 RNA features a large amount of stable secondary structures, which further promotes self-priming and non-specific priming. To address this issue, we used tagged strand-specific primers for reverse transcription using a thermostable reverse transcriptase (Figure S8A). Pre-melting and elevated reverse transcription temperature reduce the template’s secondary structure. The resulting cDNA was then processed to remove excess primers that may prime further amplification in the downstream qPCR step. Finally, qPCR was performed using a strand-specific fluorescent probe, a tag-specific primer, and an internal viral genome primer. This ensures that qPCR signal arises from primer-specific cDNA and that signal is detected specifically from the probed strand. To validate this assay, we used purified MS2 RNA and *in vitro* transcription (IVT)-generated (-) MS2 RNA (Figure S8B). Control experiments demonstrated that the (-) MS2 RNA reaction was highly specific, as it did not generate signal with a (+) MS2 RNA template (Figure S8C). While the (+) MS2 RNA reaction initially yielded nonspecific signal with the IVT-generated (-) MS2 RNA, this signal was strongly reduced by a modified IVT protocol that reduced dsRNA byproducts and readthrough products. We then identified the optimal MOI and time point for RNA harvesting after infection (highest ΔCt between (+) and (-)) to be at an MOI of 0.1 and 20 minutes post infection (Figure S8D).

Having developed a robust and reliable protocol, we then quantified MS2 phage genome injection. This analysis robustly detected positive and negative strand RNA in cells lacking a defense system, as expected. Results for cells expressing defense systems revealed a range of phenotypes (Figure 2D). PD-MS2-2 prevented detection of any MS2 RNA, comparable to an F^-^ control strain. PD-MS2-1 and PD-MS2-4 and PD-MS2-5 generated only very weak signal, indicating a nearly complete block to genome injection. PD-MS2-3 and PD-MS2-6 also showed reduced signal of both strands relative to an empty vector control, but the reductions were more modest relative to the other systems. Collectively, the decreases in adsorption corresponded well with plaquing assay phenotypes, *e.g.* PD-MS2-3 and PD-MS2-6 allowed plaquing to full EOP, but with an opaque phenotype. Taken together, our results indicated that the PD-MS2 systems examined here largely block MS2 phage adsorption such that viral genomes are not injected.

### Three defense systems against RNA phages prevent F pilus assembly

To test whether the PD-MS2 defense systems alter conjugative F pilus function, we mated donor cells producing each system with F^-^ recipients and measured transfer efficiency. Conjugation in liquid media requires an extended pilus to bind a recipient cell and retraction to form a stable mating pair^44^.

Meanwhile, transfer efficiency on solid media depends less on pilus extension and retraction and reports on more essential T4SS functions such as DNA transfer. PD-MS2 systems displayed a range of effects on bacterial mating (Figure 3A). As in SS-RT-qPCR assays, PD-MS2-1, PD-MS2-2, and PD-MS2-4 had stronger effects. PD-MS2-2, had the strongest effect with a complete ablation of liquid-media mating and strongly reduced DNA transfer efficiency on solid media (greater than 5 orders of magnitude). In contrast, other defense systems all imparted a defect on both solid and liquid media mating. For most defenses, liquid mating was more severely impaired than solid media mating, suggesting that they function via specifically targeting pilus dynamics, rather than other T4SS components. Interestingly, PD-MS2-3 appeared to have a similar ratio of liquid to solid transfer efficiency as the empty vector control, though at a lower level. This suggested that PD-MS2-3 may broadly impair F pilus assembly and function rather than specifically inhibiting pilus dynamics. These results suggest that the PD-MS2 systems examined each disrupt pilus assembly and/or retraction, leading to a decrease in DNA transfer, particularly in liquid growth media.

**Fig. 3.**
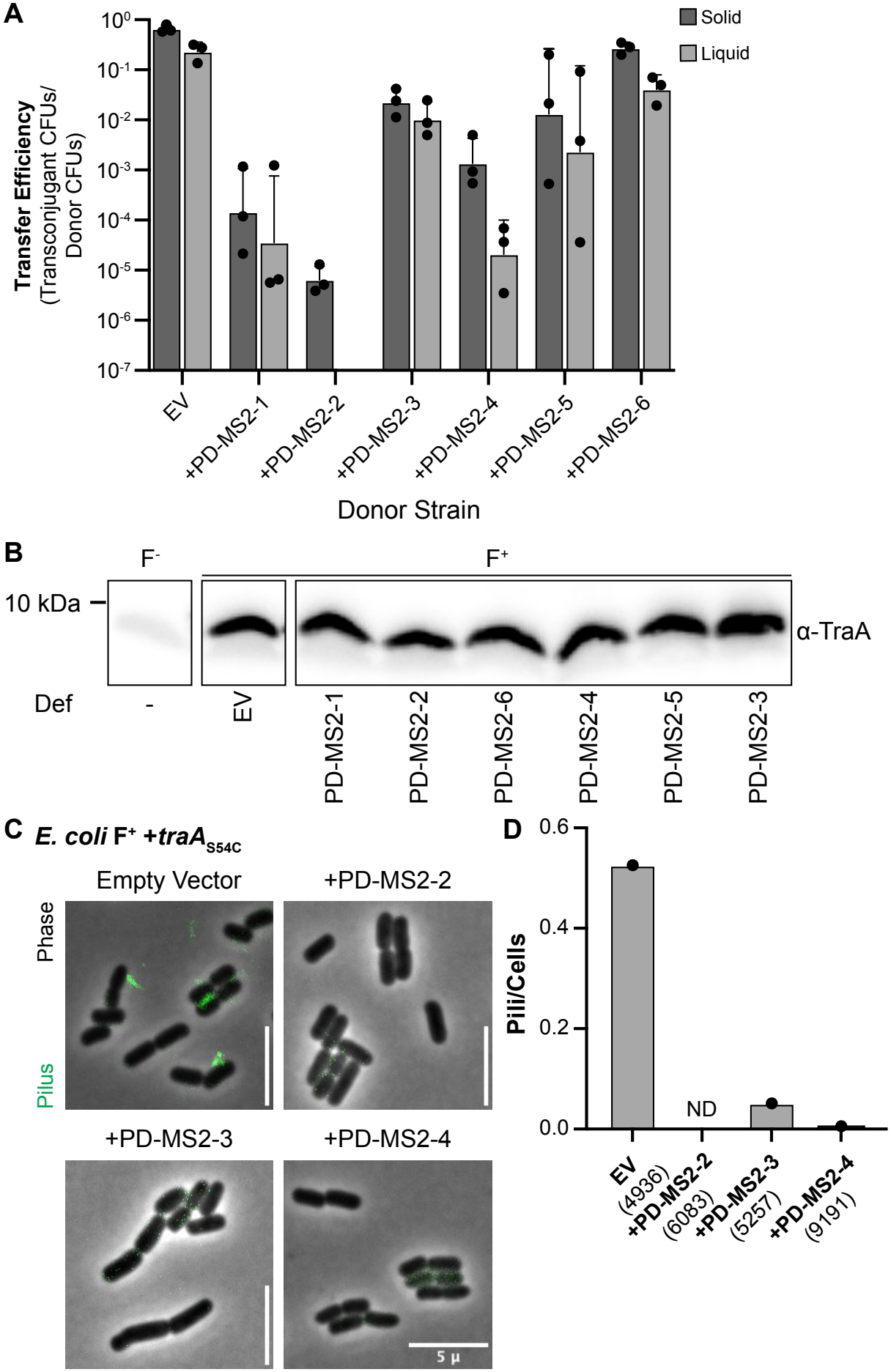
Effects of novel defense proteins on T4SS function and assembly. **a**, Geometric mean transfer efficiency of *aph*-marked F plasmid from donor cells expressing novel defense systems into F^-^ recipients. Left, dark grey bars represent bacterial matings conducted on solid media; right, light grey bars represent bacterial mating conducted in liquid media. Error bars represent geometric standard deviation. n=3 biological replicates. **b**, Immunoblotting of cell lysates of *E. coli* K12 F^+^ expressing novel defense proteins with an antibody against F pilin TraA. Representative sample of 3 biological replicates. **c**, Representative single-frame microscopy of *E. coli* K12 F^+^ expressing TraA_S54C_ and PD-MS2 defense proteins. Pili were stained with Maleimide-AF488. FITC channel psuedolored in green shows extended, labeled pili. Scale bar, 5 μm. **d**, Quantification of microscopy data in **c**, showing a small amount of short, detached pili in defense conditions. Total cells counted indicated in parentheses under defense condition.

Next, we sought to examine TraA levels in cells producing the PD-MS2 systems. TraA, the major pilin subunit, is processed by a prepilin peptidase before secretion and polymerization into a functional pilus^45^. To test whether the PD-MS2 systems disrupt expression of the *tra* genes that encode the type IV secretion system that assembles the conjugative pilus, we quantified *tra* mRNA abundance using RT-qPCR with primers specific to 5 ORFs in the *tra* mRNA, representing the major subunits of the T4SS. The *tra* mRNA was equally abundant in cells expressing each PD-MS2 as in the empty control (Figure S9). To assess TraA protein levels and maturation, we prepared protein lysates from cells producing the PD-MS2 systems and probed them by Western blot using an antibody against TraA (Figure 3B). Cells expressing each PD-MS2 system produced TraA at levels comparable to that seen in an empty vector control, with the molecular weight of TraA in each case indicating proper maturation. These results demonstrated that the *tra* operon is transcribed normally and TraA is appropriately translated and processed.

To directly visualize whether extended F pili are generated in cells harboring the PD-MS2 systems, we engineered cells to produce TraA(S54C), a TraA variant that can polymerize into functional conjugative pili that can be visualized through a fluorophore-conjugated maleimide (Figures 3C-D, S10)^46^. Both detached and extended, cell-associated pili were readily visible in cells containing an empty vector, but in cells expressing PD-MS2-2/3/4 no extended pili were detected. In cells expressing PD-MS2-3 and PD-MS2-4, detached pili were detected at much lower levels than in empty vector. In cells expressing PD-MS2-2, no pili, detached or otherwise, were detected. Collectively, our results demonstrate that these PD-MS2 systems each prevent infection by pili-dependent phages and inhibit conjugation by disrupting assembly of the F pilus.

### PD-MS2-2 depends on ADP-ribosyltransferase activity for defense

The ART-based system PD-MS2-2 is encoded next to a homolog of the known anti-phage defense nuclease OLD in a pap pathogenecity island on the bacterial chromosome of ECOR57 (Figure S5). The lack of a resident T4SS in this genome and the presence of an anti-phage defense system that inhibits T4SS function suggests a further level of genetic conflict beyond PD-MS2 and pilus-dependent phages. PD-MS2-2 may additionally function as a defense against conjugative elements, which impart phage-sensitivity to bacterial hosts. This ART shares close homology to *Rhodospirullum rubrum* DraT as well as T4 ModA and ModB (Figure 2A, Supplementary Table 3), all of which are known ADP-ribosyltransferases^47,48^. The AF3 model for the PD-MS2-2 ART also showed strong similarity to Tre1 (Supplementary Table 7), a T6SS effector proposed to kill recipient cells by ADP-ribosylating FtsZ to prevent appropriate cell division^49^, but PD-MS2-2 lacks the PAAR domain necessary for T6SS localization and secretion of Tre1^50^. Based on the structural alignment with the ART portion of Tre1, we predicted that residues R114, S148, and E191 of PD-MS2-2 would be critical for its putative ADP-ribosyltransferase activity (Figure S11). Substituting E191 with alanine or glutamine completed ablated defense (Figure 4B).

**Fig. 4.**
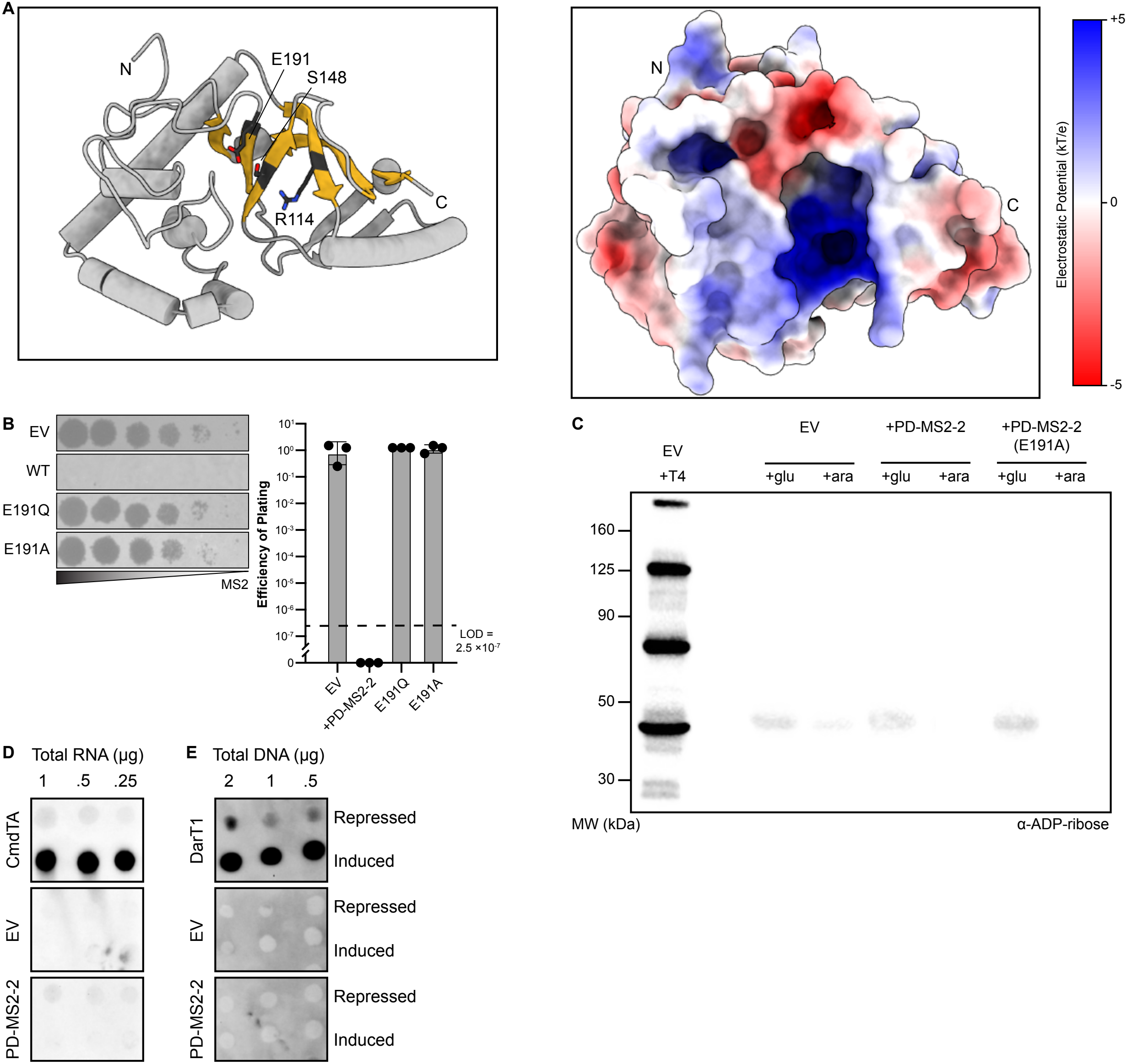
PD-MS2-2 is a putative ADP-ribosyltransferase that does not detectably ADP-ribosylate protein, DNA, or RNA. **a**, AlphaFold3 structural model of PD-MS2-2, with ART signature 6 β-sheet topology highlighted in gold. Predicted catalytic residues R114, S148, and E191, by homology to Tre1 (6DRH) labeled in dark gray. Surface electrostatics calculated using APBS shown on the right with a highly basic active site cleft. **b**, Left, bacterial plaquing assay of MS2 on *E. coli* K12 F^+^ expressing WT or point mutants of predicted catalytic residue E191. Representative sample of 3 biological replicates. Right, quantification of plaquing assay. LOD: limit of detection; EOP = 2.5 × 10^-7^. Points below limit of detection represent no plaques detected, are graphed on x axis and do not carry quantitative values. Error bar represents standard deviation. n=3 biological replicates. **c**, Immunoblotting of protein lysates of *E. coli* K12 F^+^ with antibodies against ADP-ribose. Lysates from WT *E. coli* K12 F^+^ infected with T4 as a positive control for immunoblotting of ADP-ribose or expressing PD-MS2-2, with induction. Representative sample of 3 biological replicates. **d**, Immunoblotting of purified RNA from *E. coli* K12 expressing CmdTA or PD-MS2-2 with antibody against ADP-ribose. Total RNA spotted on membrane titrated in spots from left to right. RNA extracted from cells with repressed or induced protein expression. Representative sample of 4 biological replicates. **e**, Immunoblotting of purified DNA from *E. coli* K12 expressing DarT1 or PD-MS2-2 with antibody against ADP-ribose. Total DNA spotted on membrane titrated in spots from left to right. DNA extracted from cells with repressed or induced protein expression. Representative sample of 4 biological replicates.

To identify the molecular target(s) of PD-MS2-2, we generated protein lysates from cells expressing PD-MS2-2 from an araibnose-inducible promoter and probed for ADP-ribosyl moieties using a monoclonal antibody specific for ADP-ribose. As a positive control, we also probed lysates from wild-type cells infected with phage T4, which ADP-ribosylates proteins using ModA, ModB, and Alt (Figure 4C).

Whereas T4-modified proteins were readily detected by immunoblot, no defense-specific ADP-ribosyl signal was detected in cells producting PD-MS2-2, even when deleted for a panel of known cellular proteases (Figure S12). To probe nucleic acids, both RNA and DNA were purified from cells producing PD-MS2-2 or producing CmdTA or DarT1 as positive controls that are known to modify RNA and DNA, respectively^51,52^. Nucleic acids were tested by immunobloting with α-ADP-ribose, showing that while the control ADP-ribosyltransferases modified their substrates as expected, no signal was detected for PD-MS2-2 (Figures 4D and 4E). Thus, although we find that the predicted ADP-ribosyltransferase activity of PD-MS2-2 is likely necessary for defense against MS2 phages, its precise molecular target remains unclear.

### PD-MS2-3 depends on putative protease activity for defense

PD-MS2-3 is encoded in ECOR10 on an R64-like IncFII plasmid containing multiple transposons that have completely disrupted the encoded T4SS (Figure S5). The PD-MS2-3 system is encoded directly downstream of a complete *oriT*-*nikA*-*nikB* operon, which drives relaxosome formation^53^. Without a conjugative T4SS encoded on this plasmid or elsewhere in the source genome, this plasmid is presumably incapable of conjugation and pilus-dependent phage infection, but may be mobilized when coresident with a T4SS (Figure S5). While this genome lacks a functional viral receptor, PD-MS2-3 is maintained as a functional gene and its conservation and genetic proximity to *nikAB* suggest ongoing importance in the context of mobilization. PD-MS2-3 contains a DUF2026 domain, which shows clear homology to both Atu2299, an *A. tumefasciens* protein of unknown function, and SseI, a *S. enterica* Typhimurium T3SS effector (Supplementary Table 7). SseI is secreted into host dendritic cells, where it inhibits directed migration by deamidating heterotrimeric G proteins via a side-chain-targeting reaction^54^. PD-MS2-3 lacks the N-terminal domain that mediates secretion by T3SS^55^, consistent with it functioning intracellularly to modulate anti-phage defense. Based on an alignment of a high-ranking structural model of PD-MS2-3 with the known structure of SseI (Figure S11), we found that residues C62, H120, and D132 are likely the catalytic resides of a papain-like cysteine protease enzyme (PCP) (Figure 5A). Substituting cysteine 62 to serine or alanine in PD-MS2-3 completely ablated defense against MS2 (Figure 5B). This result shows that PD-MS2-3’s putative catalytic residues are essential for its defense function.

**Fig. 5.**
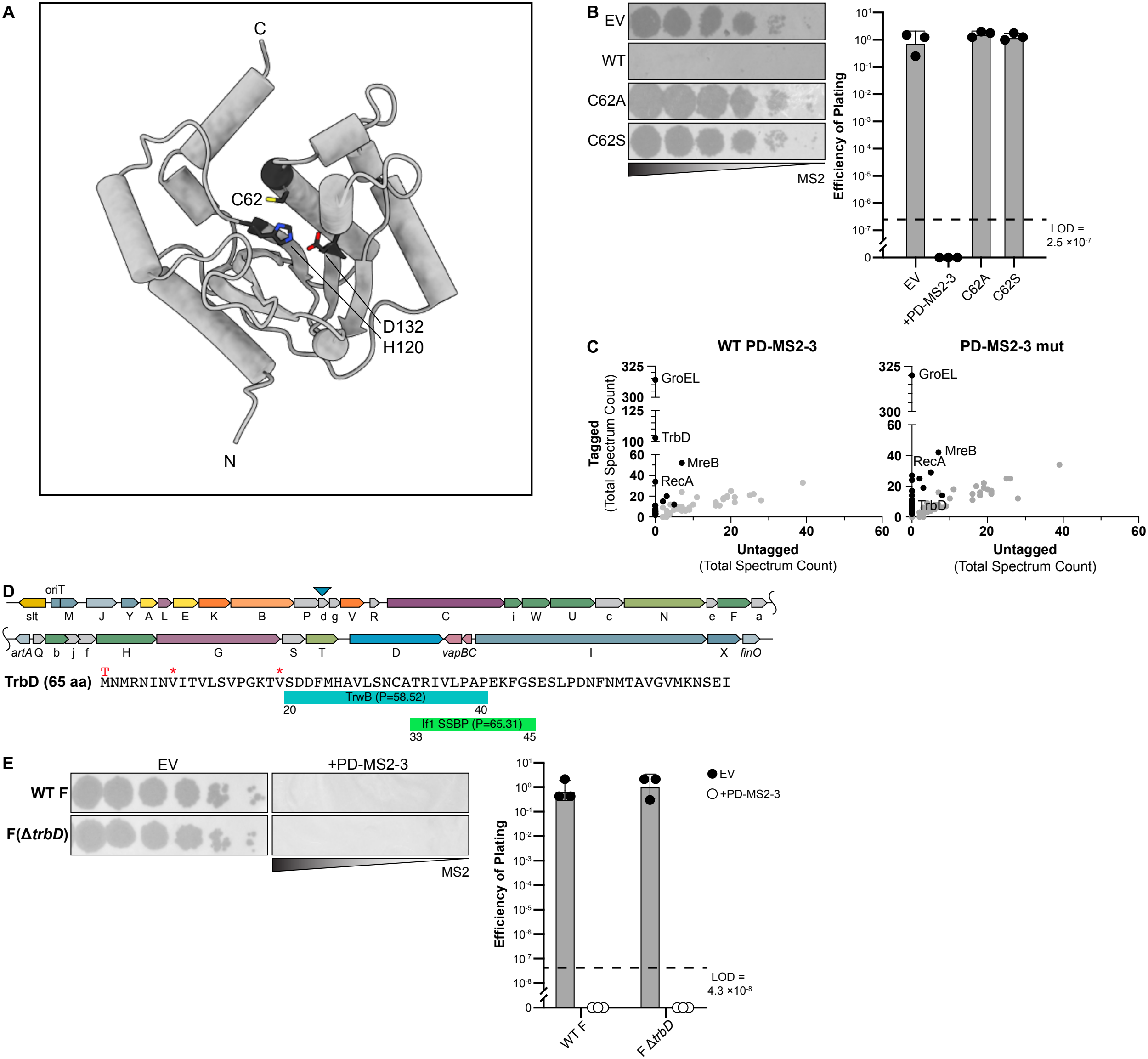
PD-MS2-3 is a putative cysteine protease-like protein that interacts with F plasmid-encoded proteins. **a**, AlphaFold3 structural model of PD-MS2-3, with predicted catalytic residues C62, H120, and D132, by homology to SseI (4G2B) labeled in dark gray. **b**, Left, bacterial plaquing assay of MS2 on *E. coli* K12 F^+^ expressing WT or point mutants of predicted catalytic residue C62. Representative sample of 3 biological replicates. Right, quantification of plaquing assay. LOD: limit of detection; EOP = 2.5 × 10^-7^. Points below limit of detection represent no plaques detected, are graphed on the x-axis and do not carry quantitative values. Error bar represents standard deviation. n=3 biological replicates. **c**, Immunoprecipitation and mass spectrometry of *E. coli* K12 F^+^ expressing WT PD-MS2-3 (left) and C62A, H120A, D132A PD-MS2-3 (right) infected with MS2 at MOI 10. Total Spectral Count of detected proteins quantified for both tagged and untagged alleles of PD-MS2-3. Split y-axis represents regions with no signal. Highest spectral count tagged hits labeled with gene name. Single replicate. **d**, Schematic showing genetic map of F plasmid *tra* operon with *tra* genes marked with their uppercase name and *trb* genes marked with their lowercase name. Outer membrane complex genes labeled in orange, inner membrane complex genes labeled in yellow, F-specific accessory genes labeled in green, T4CP labeled in blue, regulatory genes labeled in light blue, and uncharacterized genes labeled in gray. *trbD* marked with a blue triangle. Below, *trbD* amino acid sequence with best HHpred hits labeled below with gene name and probability. Possible start codons at positions 1, 9, and 21 labeled with engineered mutation above. **e**, Left, bacterial plaquing assay of MS2 on *E. coli* K12 with either WT or Δ*trbD* F plasmid and either EV or PD-MS2-3. Representative sample of 3 biological replicates. Right, quantification of plaquing assay. LOD: limit of detection; EOP = 4.3 × 10^-8^. Points below limit of detection represent no plaques detected, are graphed on x axis and do not carry quantitative values. Error bar represents standard deviation. n=3 biological replicates.

Producing PD-MS2-3 from its native position in selected hit plasmids 8 and 9 completely prevented MS2 from forming plaques (Figure S4), while a plasmid harboring only the ORF and its up- and downstream intergenic regions led to opaque MS2 clearings (Figure 2A), suggesting the native context may influence expression and thereby defense. The PD-MS2-3 locus is immediately downstream of the mobilization oriT-*nikAB* operon, which suggests it may natively be expressed from the *nikAB* promoter (Figure S13A). When expressed in context with oriT, *nikA*, and *nikB*, PD-MS2-3 provided complete defense rather than via an opaque phenotype (Figure S13B). Deletion of *nikA* and *nikB* did not ablate this strong defense phenotype, providing an optimized expression vector for PD-MS2-3 that is independent of mobilization machinery.

To identify candidate protein targets of PD-MS2-3, we added a DYKDDDDK (FLAG) tag to its N- and C-termini. N-terminal tagging disrupted defense, but C-terminal tagging had no effect (Figure S13C). Immunoprecipitations of uninfected and MS2-treated cells expressing untagged PD-MS2-3, C-terminally tagged WT PD-MS2-3, and a C-terminally tagged mutant of each catalytic residue (C62A, H120A, D132A) were performed using α-FLAG antibody-conjugated magnetic agarose beads. Analysis by SDS-PAGE revealed enriched bands in the tagged samples, suggesting co-immunoprecipitation of additional proteins and mass spectrometry identified candidate binding partners (Figure S13D, 5C). Top hits included GroEL, TrbD, RecA, and MreB, all of which were similarly detected in both infected and uninfected samples, though the total spectral count of TrbD was ∼10-fold less in samples of PD-MS2-3 point mutant. TrbD is a hypothetical ∼8 kDa protein encoded by the F plasmid *tra* operon with homology to ssDNA-binding proteins (Figure 5D). To avoid polar effects on co-operonic *tra* genes, we precisely introduced nonsense mutations by MAGE. Mutant plasmids were competent for conjugation and supported MS2 plaquing, with only a mild reduction in plaque size (Figure 5E). PD-MS2-3 provided complete defense against RNA phages in strains encoding *trbD* mutant plasmids. Further, overproducing the TrbD protein did not have any effect on conjugation, phage infection, or defense. Thus, we conclude that TrbD is not the primary target of PD-MS2-3. In addition to TrbD, RecA, TraY, and SopA were all also detected by IP-MS. RecA is known to bind ssDNA portions of open relaxosomes, TraY binds the F plasmid’s origin of transfer (*oriT*) during relaxosome formation, and SopA is plasmid partition ATPase that binds the F plasmid. The detection of these F plasmid-binding proteins, suggests that PD-MS2-3’s main target may be a part of the relaxosome, which in turn may impact the T4SS assembly machinery to inhibit pilus extension.

## Discussion

Here, we established a selection procedure for isolating defense systems that inhibit infection by RNA phages that use a conjugative pilus as their receptor and means of genome injection. Our method relates to a similar functional selection developed previously for identifying anti-phage defense systems^6^. In that prior study, we built a library of fosmids from a collection of 72 diverse strains of *E. coli* and then selected for those library clones that could provide a K12 strain of *E. coli* with defense against λ, T4, or T7 phages. In this work, we made several key modifications. First, we had to screen in a strain that harbors a conjugative pilus. Such a host strain is not capable of propagating fosmids, so we also built and screened a new plasmid-based genomic library from diverse *E. coli* strains with inserts averaging ∼6 kb. Finally, after our initial screening revealed many hits corresponding to *finO*, which encodes a transcriptional repressor of the *tra* operon, we engineered the screening host strain to harbor a FinOP-insensitive *traJ*. These modifications enabled our systematic screening for defenses against RNA phages using viral infection.

Using our modified selection procedure, we discovered six previously uncharacterized genes that inhibit RNA phage infection, likely by modulating T4SS biosynthesis and function. These genes bear some hallmarks of anti-phage defense including low GC content as well as both transposon and defense system neighbors. Rather than destroying injected nucleic acids or detecting phage molecular signatures to halt metabolism, they each appear to prevent injection of viral genomes altogether. Phage adsorption and genome injection were inhibited by each defense system to differing degrees. Further, bacterial mating and pilus assembly were also inhibited by these defense systems.

Notably, most of the PD-MS2 systems discovered here originate in conjugative plasmids. These plasmids require a pilus for contact and transfer to recipient cells, but producing a pilus leaves cells susceptible to pili-dependent phages that use the force of pilus retraction to eject and traffic RNA into host cells. The PD-MS2 systems likely reside on conjugative plasmids to mitigate the risk of infection by pilus-dependent phages, but this risk mitigation can come at a cost, as we found that some of the systems can impact bacterial conjugation efficiency. However, despite the cost of reduced mating efficiency in liquid conditions, most of the PD-MS2 systems had a milder impact on conjugation in high-cell density environments. In this way, systems like PD-MS2-4 may impart a selective permeability to the T4SS. Notably, PD-MS2-2, which is not found on a conjugative element imposes a strict inhibition of DNA transfer even when in cell-dense conditions, which suggests genetic conflict between PD-MS2-2 and incoming conjugative elements.

Other defenses against pilus-dependent phages have been reported in recent years. Prophage-encoded Type 4 Pilus (T4P, distinct from T4SS) tip subunits named P-FimU were recently discovered to displace native pilus subunits and prevent tip-adsorbing dsDNA phages from adsorbing to T4P in *Pseudomonas*^56^. Because ssRNA phages adsorb to the side of the pilus rather than the tip, P-FimU is not expected to alter RNA phage infection and none of the PD-MS2s discovered here have detectable homology to T4SS components. Bacterial proteins containing NACHT domains provide robust defense against RNA phages through detection of the proposed activator DnaJ, though how the effector domain, which is a DNase, interferes with RNA virus replication remains unclear^10,11^. This defense system proceeds via an abortive infection mechanism that prevents viral replication and spread to kin cells.

Additionally, ApeA has recently been shown to provide defense against FrSangria, a Qβ-like ssRNA phage by cleaving a specific stem loop in the phage genome^12^. Most recently, a screening platform that uses cDNA-encoded PP7 to express the phage intracellularly was used to discover six new defenses against RNA phage PP7^13^. One of those, ZwsA, was shown to mediate defense via nucleolytic cleavage of the phage genome. That screening approach is powerful in that it circumvents the technical hurdles of RNA phages’ intractable receptor, but it is unable to discover defenses that inhibit genome injection, as discovered here, or that require viral genome injection for activity like SNIPE^57^.

Our work opens up several important avenues for further work. First, the PD-MS2 systems were isolated away from their complete, native genetic context and thus possibly the regulatory networks that may enable cells to regulate PD-MS2 function. Additionally, the detailed molecular interactions and functions of each PD-MS2 remain to be characterized. Both the ART of PD-MS2-2 and the SseI protease of PD-MS2-3 bear strong similarity to known toxic proteins but did not have cognate immunity proteins and neither produced growth defects when overproduced suggesting that they likely have very specific targets. We anticipate that those targets are components of the conjugative pilus given that each of the PD-MS2 systems disrupted RNA phage adsorption and genome injection. Whether they converge on a single component of T4SS assembly and function or whether they produce similar phenotypes by acting on different molecules remains unknown. More generally, our work provides a useful screening platform for further identification of other defenses against RNA phages, which remain significantly understudied relative to DNA phages.

## Methods

### Bacteria and phage growth and culture conditions

Bacteria were cultured in LB medium at 37 °C unless otherwise stated. Phages were propagated in *E. coli* MG1655 or C-3000 in LB supplemented with 10 mM CaCl_2_, they were then centrifugated and lysate was filtered using 0.2 μ PVDF filters, concentrated using 100 kDa Amicon concentration devices, buffer exchanged into FM buffer (20 mM Tris-HCl, 100 mM NaCl, 10 mM MgSO_4_, pH 7.4), and stored with 0.1 V chloroform at 4 °C.

### Plasmid library construction

Overnight cultures of 72 *E. coli* strains (same strains as in Vassallo *et al*, 2022) from the ECOR collection^58^ and the uropathogenic UMB collection^59^ were diluted 1:100 in LB and incubated for 3 hours. Cultures were pooled and total DNA was immediately isolated by CTAB-PCI extraction. Total DNA was treated with 2 mg/mL RNase A at 60 °C for one hour. RNase-treated DNA was purified by PCI extraction. 30 μg total DNA was sheared to an average of 6 kb fragments using Covaris g-tube (Covaris) per manufacturer’s protocol. Sheared DNA was end-repaired and 5ʹ phosphorylated the using End-It DNA End Repair Kit (Lucigen) and then purified using the DNA Clean and Concentrator Kit (Zymo Research). The plasmid vector was linearized by PCR, treated with DpnI (NEB), and purified using DNA Clean and Concentrator kit (Zymo Research). Fragments were ligated to linearized vector using T4 DNA ligase (NEB) at room temperature for 2 hours, then dialyzed on 0.02 μ MCE membrane filter (MF-Millipore) against nuclease-free water at RT for 1 hour. The entire ligation reaction was electroporated into OneShot TOP10 electrocompetent cells (Thermo Fisher) and selected on LB with 100 μg mL^-1^ carbenicillin, 10 μg mL^-1^ tetracycline.

### Background strain engineering

Plasmid pSDM027, AKA pSC101::*traJ*(Δ5ʹ UTR, *E. coli* codon optimized) was generated by Gibson assembly of PCR-linearized pSC101 with PCR amplified gBlock “traJ_cdnEC_d-finP” (IDT). This gblock was designed using IDT’s codon optimization tool on the F plasmid *traJ* DNA coding sequence. The codon-optimized version is engineered to disrupt RNA-RNA interactions with FinOP, which inhibits translation of TraJ. To further disrupt hybridization, stem loop IIc was deleted from the 5ʹ UTR. Gibson assembly was transformed into DH5α by heat shock and clones were screened by Sanger sequencing. Resulting plasmid pSDM027 was electroporated into W1485 FΔ*finO* and selected on LB with 50 μg mL^-1^ spectinomycin.

### Cellular library construction

Overnight culture of *E. coli* background strain grown in SOB was diluted 1:250 in 300 mL fresh SOB and incubated at 37 °C with shaking until the culture reached OD_600_ = 0.6. Cells were then made electrocompetent by centrifugation and washing with chilled 10% glycerol twice. Centrifugation was repeated and pellets were resuspended in 250 μL chilled 10% glycerol. Resuspended cells were electroporated with 1000 ng of pooled metagenomic plasmid library and selected on LB with 50 μg mL^-1^ kanamycin, 50 μg mL^-1^ spectinomycin, 100 μg mL^-1^ carbenicillin.

### Plaquing Assays

For RNA phages, spotting plaque assays were performed as in Cormier *et al*:^39^ 100 μL overnight culture was mixed with 10 mL 10 mM CaCl_2_, 0.1% glucose, 10 μg mL^-1^ thiamine, 0.45% agar LB and spread on a 10 mL 10 mM CaCl_2_, 0.1% glucose, 10 μg mL^-1^ thiamine, 1.0% agar LB plate. Once top agar was set, 2.5 μL of 10-fold serial dilutions of phages prepared in FM buffer were spotted on plate. Once spots were dried, plates were incubated at 37 °C overnight and imaged. Antibiotics were included in both top and bottom agar as needed. For T4 and M13, 100 μL overnight culture was mixed with 3 mL 0.5% agar LB and spread on 20 mL 1.2% agar LB plates. Once top agar was set, 2.5 μL 10-fold serial dilutions of phages prepared in FM buffer were spotted on plate. Once spots were dried, plates were incubated at 37 °C overnight and imaged. Efficiency of plating (EOP) was calculated as observed titer of phages on test strains divided by observed titer of phages on empty vector control strains. For two defense hits, opaque bacterial growth into zones of clearing were observed and often individual plaques were not observed. These observations were defined as *opaque* or *o* phenotype.

### Selection

We conducted 6 total selection experiments with both liquid infection and the previously described ’tab’ selection procedure^6,60^. For each selection, an inoculum of 50 μL of high titer library or empty vector stock was inoculated into 5 mL LB or SOB containing 100 μg mL^-1^ carbenicillin and/or 10 μg mL^-1^ tetracycline to select for plasmid library; 25 μg mL^-1^ chloramphenicol or 50 μg mL^-1^ kanamycin to select for F plasmid; 50 μg mL^-1^ spectinomycin to select for pSDM027; and 10 mM CaCl_2_. Inocula were incubated at 37 °C with shaking to midlog (1-3 hours, OD_600_ =0.5 -1.0). For tab screens, cultures were adjusted to OD_600_ = 1.0 and 0.1 mL (∼1 × 10^7^ CFUs) were added to one side of an empty 15 cm Petri dish. A tenfold serial dilution of MS2 and/or Qβ to 10^-6^ was prepared in FM buffer and 0.1 mL phage or FM buffer was added to the other end of each Petri dish. Supplemented molten 0.5% agar LB (10-20 mL) with antibiotics was added to plate and briefly mixed to disperse bacteria and phage. Plates were incubated at 37 °C overnight. Bacterial colonies were picked from each plate with a difference in number of colonies between control and library samples and streaked on LB with 100 μg mL^-1^ carbenicillin. For liquid selections, 100 μL culture was mixed 100 μL serial dilutions of phages and 800 μL media containing antibiotics and salts as above in wells of a 24-well plate. Infections were incubated at 37 °C with shaking for 2 hours. The entire volume of each well was centrifugated at 12,000 × g for 2 minutes and cell pellets were resuspended in SOB and a small volume was streaked on LB with 100 μg mL^-1^ carbenicillin. Single clones were cultured in LB with 100 μg mL^-1^ carbenicillin, miniprepped, and sequenced by Sanger sequencing and/or nanopore sequencing. For selections with 2 rounds, total surviving cells were pooled after selection, miniprepped, and selected plasmids were electroporated into fresh background strains. Selections were then repeated as above.

### Hit identification and validation

Purified plasmids from selections were sequenced by Sanger sequencing and/or nanopore sequencing. Resulting sequences were aligned to genomic sequences of input strains by BLAST. Aligned insert sequences were aligned to MG1655 (NC_00913-3) and the F plasmid (NC_002483) by BLAST. Purified plasmids without strong homology to either MG1655 or the F plasmid were transformed into W1485 FΔ*finO* [pSC101::Δ5’_UTR-*traJ*_EC_] by electroporation and were tested for defense by spotting plaque assay. Plasmid insert sequences of defensive plasmids were aligned to reference sequences of input genomes. Existing annotations were verified by BLASTp. Candidates were selected based on their operonic structure: overlapping or immediate neighbors were tested together, while gaps greater than 100 bp between ORFs were treated as distinct operons and were tested separately. Co-directional ORFs forming operons were systematically subcloned by PCR and Gibson assembly cloning. Constructs were tested for phage defense via spotting assay with MS2.

### Bioinformatics

FinO amino acid sequences selected in screen were aligned via multiple sequence alignment using MAFFT version 7 webserver (https://mafft.cbrc.jp/alignment/server/index.html). Pairwise alignment identity was graphed as a heat map. Genes sufficient for defense were aligned against one another by BLAST to identify homologs. Amino acid sequences were analyzed by a suite of bioinformatic tools including BLASTp and HHPred web server (https://toolkit.tuebingen.mpg.de/tools/hhpred) for identification of homologs, SignalP6.0 (https://services.healthtech.dtu.dk/services/SignalP-6.0/) and DeepTMHMM v1.0.24 (https://dtu.biolib.com/DeepTMHMM) for prediction of subcellular localization, and modeling via AlphaFold3 for structural modeling. AlphaFold3 was run on the AlphaFold Server (https://alphafoldserver.com/) server on 7 May 2026. Full-length amino acid sequences were submitted as monomers; each job used 1 model seed producing 5 predictions; top ranked models (samplel 0) are shown. To label domains in Figure 2, we used the top HHPred hit for each protein and included transmembrane or secretion signals as detected with SignalP6.0 and DeepTMHMM. High ranking PD-MS2-2 and PD-MS2-3 structural models were analyzed via FoldSeek web server (https://search.foldseek.com/search) in 3Di+ AA mode against PDB100 on 17 September 2026.

### Abortive Infection Test

Saturated overnight cultures were diluted to OD_600_ 0.05 in LB with necessary antibiotics and 10 mM CaCl_2_ and incubated at 37 °C with shaking. After 1 hour, cultures were normalized to exactly OD_600_ 0.1 and aliquoted to optic grade 96-well plates. 10-fold serial dilutions of phages prepared in FM buffer were added to wells. Plate was incubated in BioTek Synergy H1 Microplate Reader at 37 °C with double orbital shaking for 24 hours with OD_600_ measurement every 5 minutes.

### Adsorption Assay

Saturated overnight cultures were diluted to OD_600_ 0.05 in LB with necessary antibiotics and 10 mM CaCl_2_. After 3 hours, cultures were normalized to exactly OD_600_ 0.4 in prewarmed 10 mM CaCl_2_ LB by centrifugation, discarding supernatant, and resuspension. Cells were incubated at 37 °C without shaking for 5 minutes to regenerate F pili. MS2 at MOI 0.01 was added to cells gently and incubated at 37 °C for 15 minutes. Cells were immediately placed on ice and centrifugated at 21,130 x g for 2 minutes at 4 °C. Supernatant was titered by plaquing assay and % adsorbed MS2 was calculated as [(Input PFUs -Unadsorbed PFUs) / Input PFUs] × 100.

### RNA Extraction

Overnight cultures grown in LB with antibiotics were diluted to OD_600_ = 0.05 in LB with or without 10 mM CaCl_2_. Cultures were incubated at 37 °C with shaking for 3 hours. OD_600_ was adjusted to 0.4 in 1 mL LB containing 10 mM CaCl_2_. Samples were incubated at 37 °C in a static water bath for 5 minutes to regenerate F pili. For RNA extractions from infected cells, 100 μL of MS2 were to MOI 0.1, unless specified, and incubated at 37 °C for 20 minutes, unless specified. Once complete, samples were immediately transferred to ice, then centrifugated at 21,000 × g for 2 minutes at 4 °C. Supernatant was discarded, pellets were resuspended in chilled PBS Stop buffer (9.5% ethanol, 0.5% citrate buffered phenol), and transferred to fresh tubes. Centrifugation was repeated, supernatant was discarded, and pellets were resuspended in 400 μL preheated Trizol preheated and incubated at 65 °C and 2000 rpm in a thermomixer for 10 minutes. Samples were flash frozen and thawed at room temperature to aid with lysis. Fully thawed samples were centrifugated at 21,000 × g for 5 minutes at 4 °C. Supernatant was processed via Direct-zol RNA miniprep kit (Zymo Research) following the manufacturer’s protocol. RNA was treated with Ambion TURBO DNase (Invitrogen) following the manufacturer’s protocol, then processed using MEGAclear Transcription Clean-Up Kit (Invitrogen) following the manufacturer’s protocol.

### RT-qPCR

Total RNA was diluted to 50 ng/μL and 250 ng total was treated with SuperScript III (Invitrogen) using random hexamers following the manufacturer’s protocol. RT-PCR reactions were prepared by mixing 2 μL cDNA or DNA standards, 1.25 μL of each primer (2.4 μM), and 5 μL 2× SYBR Green Real-Time PCR Master Mix (Thermo Fisher) and nuclease-free water to 10 μL. Reactions were incubated in LightCycler 480 Instrument II with an initial denaturation at 95 °C for 10 minutes, followed by 40 cycles of denaturation at 95 °C for 15 seconds and annealing/extension at 60 °C for 1 minute with detection at the end of extension. Final melting curve was performed by gradual increment of temperature from 60 to 95 °C with continuous detection. Cp was calculated using LightCycler 480 software. Fold gene expression change was calculated as 2^-ΔΔCp^ using *gyrB* expression as housekeeping gene.

### *In Vitro* Transcription

*In vitro* transcription (IVT) template for synthesis of control (-) MS2 RNA was designed using an antisense promoter containing the T7 promoter and hybridizing to the MS2 genome downstream of loci probed in RT-qPCR. Reverse primers included or ablated (+) probe site. Template dsDNA was generated by PCR and amplicon migration was tested by gel electrophoresis. Optimized template DNA was then treated with XhoI (NEB) restriction enzyme, preventing spurious self-hybridized ssDNA amplicons from generating RNA with 3’ (+) sequences. IVT was performed using MegaScript T7 Transcription Kit (Invitrogen) according to manufacturer’s instructions. In short, nuclease-free water, NTPs, reaction buffer, 250 ng template DNA, and T7 RNA polymerase were added sequentially at room temperature, mixed thoroughly, and incubated at 37 °C for 2 hours. RNA was processed using MegaClear Transcription Clean-Up Kit (Invitrogen), quantified by nanodrop, and stored at -80 °C or immediately used for strand-specific RT-qPCR. RNA quality was assessed by AATI Fragment Analyzer, PAGE, or bleach agarose gel electrophoresis.

### Strand-specific RT-qPCR

Total RNA was diluted to 50 ng/μL and 250 ng was mixed with 2 μL gene-specific primers containing tags (10 μM),^43^ 1 μL dNTPs (10 mM), and nuclease-free water to 14.5 μL and incubated at 95 °C for 5 minutes to fully melt secondary structures. Samples were immediately incubated on ice for 1 minute. A premixed master mix containing 20 U SUPERase•In RNase Inhibitor (Invitrogen) and Maxima H Minus Reverse Transcriptase 5× RT Buffer and 100 U Maxima H Minus RT (Thermo Fisher) were added to samples and mixed thoroughly. First strand synthesis reactions were incubated in thermalcycler at 65 °C for 30 minutes and 85 °C for 5 minutes, then 1 μL RNase H was added reactions and incubated at 37 °C for 20 minutes. Samples were processed using ZymoClean DNA Clean and Concentrator Kit (Zymo Research) using manufacturer’s protocol for purifying cDNA. RT-PCR reactions were prepared by mixing 2 μL cDNA or control template, 1 μL of each primer (3 μM), 1 μL gene-specific fluorescent probes (2.5 μM), and 2× iTaq Universal Probes Supermix (Bio-Rad). Reactions were incubated in LightCycler 480 Instrument II with an initial denaturation at 95 °C for 2 minutes, followed by 40 cycles of denaturation at 95 °C for 15 seconds and annealing/extension at 60 °C for 1 minute with detection at the end of extension. Final melting curve was performed by gradual increment of temperature from 60 to 95 °C with continuous detection. Cp was calculated using LightCycler 480 software. Absolute quantification used standard curves of 10-fold dilution series of DNA performed in technical triplicate. No host-gene normalization was performed, as readout is viral and not of host transcription. Calculated copy number is reported, with limit of quantification and limit of detection labeled on graphs.

### Conjugation Assay

Overnight cultures of donor strains and a streptomycin-selectable recipient strain, EPI300, were grown in LB with antibiotcs as necessary were diluted to OD_600_ = 0.05 in LB. Cultures were incubated at 37 °C with shaking for 3 hours and OD_600_ was adjusted to 0.4 in 1 mL for each culture. 100 μL each of donor and recipient cultures were mixed briefly in 1.5 mL Eppendorf tubes. Liquid matings were incubated at 37 °C for 90 minutes and solid media matings were spread on LB agar plates and incubated at 37 °C overnight. Resuspened solid matings and liquid matings were serially diluted 10-fold, and 2.5 μL cells were spotted in triplicate on LB including antibiotics specific for donors (100 μg mL^-1^ carbenicillin, 50 μg mL^-1^ kanamycin), recipients (50 μg mL^-1^ streptomycin), and transconjugants (50 μg mL^-1^ streptomycin, 50 μg mL^-1^ kanamycin) and incubated at 37 °C overnight. Total cells for each condition were quantified and transfer efficiency was calculated as total transconjugants divided per total donor cells.

### Protein extraction

Overnight cultures grown in LB with antibiotics were diluted to OD_600_ = 0.05 in LB with necessary antibiotics. Cultures were incubated at 37 °C with shaking for 3 hours. Cultures were centrifugated at 4,000 × g for 10 minutes at 4 °C, supernatant was discarded, and cell pellets were resuspended in ∼1 mL lysis buffer (25 mM Tris-HCl pH 8, 150 mM NaCl, 1 mM EDTA pH 8, 1% Triton X-100, cOmplete Protease Inhibitor Cocktail (Roche), 1 μL mL^-1^ ReadyLyse (Novagen), 1 μL mL^-1^ Benzonase Nuclease (Millipore), 5% glycerol) normalizing concentrations between samples. Cells were lysed by two freeze-thaw cycles in liquid nitrogen and room temperature. Lysates were clarified by centrifugation at 21,000 × g for 10 minutes at 4 °C.

For immunoblotting of PD-MS2-2 with a panel of protease mutants, midlog cells were grown as above, with induction by arabinose to a final concentration of 0.1% at 1 hour with an additional hour of growth. For T4-infected control, 40 μL T4 stock was added to control strain and incubated for 15 minutes. 1 mL of each sample was centrifugated at 21,000 × g for 1 minute at 4 °C. Supernatant was discarded and pellets were resuspended in 25 μL per OD_600_ = 1 lysis buffer (1× B-PER II (Thermo Scientific), 10 U μL^-1^ ReadyLyse (Novagen), 2 μL mL^-1^ Benzonase Nuclease (Millipore)) and incubated at room temperature until samples clarified. Samples were centrifugated at 15,000 × g for 5 minutes at 4 °C, lysate was transferred to fresh tubes, and 4× Laemmli buffer was added. Samples were incubated at 70 °C for 10 minutes, then flash frozen in liquid nitrogen and stored at -80 °C.

### Western blots

For immunoblotting with antibody against TraA, overnight cultures grown in LB with antibiotics were diluted to OD_600_ = 0.05 in LB and incubated at 37 °C with shaking for 2 hours. 1 mL samples were centrifugated at 5,000 × g for 15 minutes at room temperature, then supernatant was discarded and pellets were resuspended in 50 μL PBS. 50 μL 2× Laemmli buffer was added and samples were boiled at 98 °C for 5 minutes.

For all immunoblotting, samples were resolved by 4-20% Mini-Protean TGX Precast Protein gels (Bio-Rad) or 16.5 % Mini-PROTEAN Tris-Tricine Gel (Bio-Rad) for α-TraA immunoblotting SDS-PAGE and transferred to a PVDF membrane. Membranes were incubated with anti-FLAG (Cell Signaling Technologies, 1:1000), anti-ADP-ribose (1:1000), or mouse anti-TraA (generously shared by Peter Christie, 1:2000). Next, membranes were incubated with horseradish peroxidase (HRP)-conjugated anti-rabbit secondary antibodies (Thermo Fisher) or anti-mouse secondary antibodies (Thermo Fisher) at a final concentration of 1:1000. Blots were developed using SuperSignal West Femto Maximum Sensitivity Substrate (Thermo Fisher Scientific) and imaged with a ChemiDoc MP Imaging System.

### Microscopy

Bacterial strains MG1655 F::*cat* [pTrc99A::*traA*^S54C^] [pSC101::Δ5’ UTR-*traJ*_EC_] containing arabinose-inducible expression vectors for defense systems as indicated were inoculated into 5 mL LB containing antibiotics for selection and incubated at 37 °C with shaking overnight. Saturated cultures were diluted to OD_600_ 0.05 in 5 mL fresh LB without antibiotics and incubated at 37 °C with shaking. At indicated time points, added arabinose to induce expression of defense systems and resumed incubation until cultures reached OD_600_ 0.4, about 2 hours total. Transferred 100 μL cells to fresh 1.5 mL Eppendorf tubes and gently mixed with 1 μL 5 mg/mL Alexa Fluor 488 C_5_ Maleimide (Invitrogen) by swirling. Incubated at 37 °C without shaking for 30 minutes. Centrifugated cells at 2,500 x g, discarded superantant, and resuspended cells 0.2% arabinose RDM. Added 10 μL onto 0.2% arabinose, 1.0% agarose (Invitrogen, 16500-100) RDM pads prepared on glass microscopy slides with Gene Frames (Thermo Scientific).

Samples were imaged with phase contrast and epifluorescence channels on a Zeiss Observer Z1 microscope with a 100×/1.4 oil-immersion objective lens and a Colibri illumination system. Samples were kept at 37 °C during imaging by using a XLmulti S incubator (Pecon) and Heating Unit XL and TempModule S (Zeiss). An Orca Flash 4.0 camera (Hamamatsu) and Metamorph (Molecular Devices) were used for imaging. Image analysis was done using Fiji (ImageJ) and Omnipose. All samples in an experiment are shown with similar brightness unless otherwise noted.

### Nucleic acid immunoblotting

To extract DNA, 1 mL saturated overnight bacterial culture was centrifugated at 8,000 × g for 2 minutes at RT. Supernatant was discarded and cell pellet was resuspended in 600 μL Qiagen Cell Lysis Solution and incubated at RT for 15 minutes. 0.5 μL 100 mg/mL RNase A (Invitrogen) was added and samples were incubated at 37 °C for 15 minutes. 200 μL Qiagen Protein Precipitation Solution was added and samples were incubated on ice for 10 minutes. Samples were centrifugated at 21k × g for 5 minutes.

Supernatant was transferred to fresh tubes containing 600 μL isopropanol and centrifugated at 21k × g for 1 minute. Supernatant was discarded and DNA pellet was washed with 600 μL 70% ethanol twice. DNA pellet was air dried and resuspended in 100 μL TE. DNA was quantified by nanodrop. RNA was extracted from cells as described above.

Prepared 500 ng/μL, 250 ng/μL, and 125 ng/μL dilutions in nuclease free water and spotted 2 μL on a Cytiva (Hybond) Nylon-N+ blotting paper. Let sample rest on nylon for 5 minutes. Treated in 2 minute prewarmed stratalinker at 1200 μJ. Blocked in 0.2% I-block PBS-T at room temperature with shaking for 1 hour, then treated with rabbit α-ADP-ribose mAb (Cell Signaling Technologies, 1:1000). Next, membranes were incubated with horseradish peroxidase (HRP)-conjugated anti-rabbit secondary antibodies (Thermo Fisher) or anti-mouse secondary antibodies (Thermo Fisher) at a final concentration of 1:1000. Blots were developed using SuperSignal West Femto Maximum Sensitivity Substrate (Thermo Fisher Scientific) and imaged with a ChemiDoc MP Imaging System.

### Immunoprecipitations

Equal volumes of normalized cell lysates were incubated with Pierce α-FLAG agarose beads washed three times in wash buffer (25 mM Tris-HCl pH 8, 150 mM NaCl, 1 mM EDTA pH 8, cOmplete Protease Inhibitor Cocktail (Roche), 5% glycerol) with shaking for 1 hour at 4 °C. Using a magnetic rack on ice, beads were washed three times in high salt buffer (25 mM Tris-HCl pH 8, 350 mM NaCl, 1 mM EDTA pH 8, cOmplete Protease Inhibitor Cocktail (Roche), 5% glycerol), transferring to fresh tubes for each wash. Nonreducing 1x Laemmli buffer was added to beads and beads were boiled at 98 °C for 5 minutes. Using a magnetic rack, supernatant was transferred to fresh tubes, treated with βME, and used for analysis by SDS-PAGE and Western Blot as above.

### IP-MS

On-bead reduction, trypsin digest, and LC–MS/MS were done by the MIT Biopolymers and Proteomics Core as previously described12/21/26 8:05:00 PM. In brief, proteins were reduced for 1 h at 56 °C with 10 mM dithiothreitol (Sigma) and then alkylated for 1 h at 25 °C in the dark with 20 mM iodoacetamide (Sigma). Proteins were digested with modified trypsin (Promega) overnight in 100 mM, pH 8 ammonium bicarbonate at a 1:50 enzyme:substrate ratio. Formic acid (99.9%, Sigma) was added to stop trypsin digest. Digested peptides were desalted using Pierce Peptide Desalting Spin Columns (Thermo) then lyophilized. Peptides were separated on a PepMap RSLC C18 column (Thermo) over 90 min by reverse phase HPLC (Thermo Ultimate 3000) before nano-electrospray with an Orbitrap Exploris 480 mass spectrometer (Thermo). Mass spectrometer run was done in data-dependent mode. Full scan parameters were resolution of 120,000 across 375–1600 *m*/*z* and maximum IT 25 ms. This was followed by MS/MS for as many precursor ions in a two second cycle with a resolution of 30,000, dynamic exclusion of 20 s, and a NCE of 28. Detected peptides were mapped to MG1655, F plasmid, defense plasmid vector, and MS2 protein sequences and the abundance of proteins were estimated by total spectrum counts.

### MAGE

Cells containing pORTMAGE2 were grown in LB with 100 μg mL^-1^ carbenicillin at 30 °C with shaking overnight. Saturated cultures were diluted 1:100 in fresh media and grown to OD_600_ = 0.5. They were then incubated at 42 °C with shaking in a water bath for 15 minutes to induce expression of recombinases. Cells were chilled and washed twice by centrifugation and resuspension in 10% glycerol. Cells were then mixed with 1 μL 10 μM oligonucleotides and electroporated. Cells were recovered in SOC at 37 °C with shaking for 1 hour and a portion of the cells was plated for screening by colony PCR. The remaining portion of cells was used to seed a further cycle of MAGE. Cycles were repeated 4 times. Oligonucleotides were designed as in Nyerges *et al* (2016)^62^.

## Supplementary Figure Legends

**Fig.S1 | Genetic library construction. a**, Left, agarose gel electrophoresis of DNA reagent input into library plasmid ligations. Size standards are NEB 1 kb ladder PLUS, ranging from 100 bp to 10 kb. PCR linearized vector pBR322-lin migrates at the expected length (4365 bp). Pooled, sheared genomic DNA from 72 *E. coli* strains migrates at a normal distribution around the calibrated 6 kb fragment size. Right, electroporation of One Shot TOP10 electrocompetent cells (Invitrogen) with 10 pg supercoiled pUC19 control, negative control (pBR322-lin ligated without insert), and pBR322-lin ligation with ECOR+ gDNA to TOP10 cells. Coverage is calculated to ∼9-fold coverage of source genomic content. **b**, Engineered background strain for selections, *E. coli* K12 F^+^ [pSC101::*traJ*], electroporated with 1 μg plasmid library and spotted on LB agar and selective media as a 10-fold dilution series. Coverage in cell library is calculated to ∼1-fold coverage of source genomic content. **c**, Pooled, expanded cell library is spotted on different selective media as a 10-fold dilution series. Kanamycin resistance is provided by F plasmid, spectinomycin and streptomycin resistance are provided by pSC101::*traJ*, and carbenicillin and tetracycline resistance are provided by plasmid library. Chloramphenicol and gentamicin resistance are provided by library plasmid inserts and are evidence of successful ligation of diverse bacterial genes into library.

**Fig. S2 | MS2-mediated selection of library as a titration of MOIs.** Tab selection method plates of MS2 with cells containing the plasmid library or an empty vector control. Bacterial libraries were mixed with serial dilutions of phage MS2 in soft agar and incubated overnight at 37 °C for selection. Fewer bacterial colonies are detected in empty vector control compared to library across this wide range of MOIs, suggesting plasmid inserts enable cell survival of phage infection. Representative sample of 5 distinct selections.

**Fig. S3 | Distinct FinO homologs are selected in the absence of additional expression engineering. a**, Heatmap of pairwise alignments in MAFFT multiple sequence alignment of each selected *finO* homolog’s amino acid sequence. Data includes the WT F plasmid *finO* homolog, which is truncated by an IS3 insertion, and requires scoring only non-gap overlap. FinO homologs are all highly similar, ranging in amino acid % identity from 89-100. **b**, Tenfold dilutions of phages MS2 and M13 on lawns of *E. coli* K12 F^+^ with no additional plasmids (left), empty expression vector (middle), and engineered TraJ (right). Engineered TraJ prevents bacterial growth in phage MS2 clearings, making them more translucent. Bottom, supplemented 10 mM CaCl_2_ in both bottom and top agar improves plaque appearance and tranluscence, signifying stronger phage replication and cell death. Visible colonies represent F pilus mutants.

**Fig. S4 | Validation of selection hits by plaquing assay. a,** Tenfold dilutions of phages T4 and MS2 on lawns of bacteria containing selection hit plasmids. Hit plasmids were isolated from selected clones, sequenced, and plasmids containing inserts without homology to MG1655 or F plasmid were introduced into fresh *E. coli* K12 F^+^. Representative samples of 3 biological replicates. **b**, Quantification of plaquing data; error bars represent standard deviation. ND: no plaques detected.

**Fig. S5 | Source contigs of inserts. a**, Genetic maps of native mobile genetic elements from which PD-MS2 defense systems originate. Conjugative and mobilizable plasmids represent complete circular sequences linearized for clarity. Chromosomal pathogenicity islands (Hits 05 and 14) represent complete insertion sequence relative to MG1655, which lacks both. Each genetic map is labeled with selected hits encoded and source strains. Plasmid inserts from selection highlighted in yellow. Legend in top right show gene categorization by highest ranking BLASTp hit. Green: type 4 secretion system genes, beige: type 6 secretion system genes, teal: P fimbriae virulence factor genes, orange: identified PD-MS2 defense system, red: known defense gene, purple: hypothetical protein, white: other known gene, gray: transposon. All genetic maps to scale, scale bar = 5 kb.

**Fig. S6 | New defense system against T4 neighbors new defense system against MS2. a,** Genetic map of Hit 13 plasmid insert with genes annotated by best BLASTp hit. Known defense gene *apeA* in red, newly discovered defenses in orange, known genes in white, hypothetical proteins in purple, transposon genes in gray, and type I T-A system agr-dqlB in green and white. Genetic map to scale. **b**, Plaquing assay of bacteria expressing hit 13 ORFs from an arabinose-inducible expression vector with tenfold serial dilutions of T4 and MS2. Representative image of 3 biological replicates. **c**, Quantification of plaquing data; error bars represent standard deviation. *o:* opaque phenotype. glu: glucose; ara: arabionose.

**Fig. S7 | AlphaFold3 Models of newly discovered MS2-targeting defense systems.** Left, top-ranked structural models of each PD-MS2 protein using AlphaFold3 is shown colored by pLDDT (high pLDDT: blue; low pLDDT: red). Middle, pLDDT plot for each residue of top-ranked AlphaFold3 model. Right, Predicted aligned error (PAE) for each residue of top-ranked AlphaFold3 model.

**Fig. S8 | Strand-specific RT-qPCR experimental design and validation. a**, Schematic of strand specific RT-qPCR for (+) and (-) MS2 RNA. Tagged strand specific primers hybridize on opposite strands in loci distant from one another. High temperature first strand synthesis (FSS) generates tagged cDNA and cDNA purification removes excess FSS primers. qPCR using fluorescent probes, tag-specific primers, and viral primers specifically detect signal at designated locus as an increase in fluorescence after probe hydrolysis. **b**, (-) MS2 RNA standard *in vitro* transcription (IVT) scheme. Plasmid encoded MS2 genome serves as a template with IVT template primers and SS-RT-qPCR probe locus labeled. PCR generates linear dsDNA IVT templates of two distinct lengths that include (-)_1_ or do not (-)_2_ (+) probe locus. IVT yields RNA of expected migration size for (-)_2_, but includes a contaminant for (-)_1_. **c**, SS-RT-qPCR of purified (+) MS2 RNA or (-) MS2 RNAs generated by IVT. (+) MS2 RNA yields strong signal for (+) specific RT-qPCR, but not for (-) specific RT-qPCR, demonstrating that (-) specific reaction is strand specific. (-)_1_ MS2 RNA containing contaminant yields similar signal for both (+) and (-) specific RT-qPCR. (-)_1_ MS2 RNA generated via IVT from a template treated with XhoI, which disrupts looping PCR products, improves ΔCt of (-) specific reaction to (+) specific reaction to 3.95, corresponding to ∼15-fold improvement in specificity. (-)_2_ provides strong (-) specific signal and very weak (+) specific signal, indicating the presence of additional contaminants in (-)_1_ XhoI sample, likely dsRNA byproducts. 2 or 3 technical replicates. **d**, *E. coli* K12 F^+^ was infected with a titration of MS2 MOI as a time course, then RNA was purified and analyzed via SS-RT-qPCR method. ΔCt is graphed to identify highest differential between each signal. 10 minutes at MOI 1 has the highest ratio, but (-)-specific signal is too low for robust measurement. 20 minutes at MOI 0.1 has the highest dynamic range between (-) and (+) specific signal and is used for further experiments. 3 biological replicates.

**Fig. S9 | RT-qPCR of *tra* genes demonstrates lack of transcriptional repression by defense systems.** Representative genes from each T4SS structure were selected for RT-qPCR: *traA* (pilin), *traB* (OMC), *traC* (IMC), *traD* (T4CP), and *traI* (relaxosome). Fold Gene Expression, calculated using *gyrB* as a housekeeping gene, shows all RNA sequences are detected similarly to EV, ruling out transcriptional repression or mRNA degradation.

**Fig. S10 | Maleimide-conjugated labeling of F pili for microscopy. a**, Schematic of pilus microscopy strain construction and staining strategy. An *E. coli* K12 F^+^ strain was engineered to contain a FinO-resistant *traJ* expression vector, an arabinose-inducible PD-MS2 expression vector, and a *traA* S54C expression vector. TraA does not natively encode cysteine and replacement of S54 with cysteine enables chemical conjugation of AF-488 maleimide for fluorescent visualization by microscopy. **b**, Top, plaquing assays of microscopy strains described in **a**, induced with 0.2% arabinose and infected with 10-fold dilution series of T4 and MS2. Represenative sample of 3 biological replicates. Bottom, quantification of plaquing assays. glu: 0.4% glucose, ara: 0.2% arabinose, ND: not detected. Open circle points represent not detected, are plotted on x-axis, and carry no quantitative value. Error bars represent standard deviation. 3 biological replicates.

**Fig. S11 | Alignment of PD-MS2-2 and PD-MS2-3 to strongest structural homologs. a**, PD-MS2-2 AF3 model aligned to Tre1 (6DRH) using cealign. Catalytic residues of PD-MS2-2 and Tre1 labeled. **b**, PD-MS2-3 AF3 model aligned to SseI (4G2B) using cealign. Catalytic residues of PD-MS2-3 and SseI labeled.

**Fig. S12 | Protease mutant panel for α-ADP-ribose immunoblotting.** Left, α-ADP-ribose Western blot of protein samples from control (*E. coli* K12 infected with T4, which encodes ADP-ribosyltransferases) and *E. coli* K12 F^+^ strains with protease deletions and expressing PD-MS2-2-FLAG from an arabinose-inducible expression vector, induced with 0.2% arabinose. Failure to detect ADP-ribose signal demonstrates that proteases do not degrade PD-MS2-2 modified proteins. Right, α-FLAG Western blot of same protein samples as in left from *E. coli* K12 F^+^ strains with protease deletions and expressing PD-MS2-2-FLAG. Increased signal from Δ*lon* suggests Lon-mediated degradation of PD-MS2-2.

**Fig. S13 | PD-MS2-3 permits C-terminal tagging for immunoprecipitation. a,** Genetic map of PD-MS2-3 genetic locus, showing origin of transfer (oriT), which overlaps *nikAB* promoter. Solid black lines represent sequence present in indicated plasmid; dotted lines represent sequence deleted from indicated plasmid. **b**, Plaquing assay of *E. coli* K12 F^+^ expressing PD-MS2-3 expression vectors shown in **a** with tenfold dilution series of T4 and MS2. Representative sample of 2 biological replicates. **c**, Plaquing assay of *E. coli* K12 F^+^ expressing PD-MS2-3 WT and point mutants FLAG tagged at their N- and C-termini with T4 and MS2. Representative sample of 3 biological replicates. **d**, Immunoprecipitation of PD-MS2-3 WT and point mutant resolved by SDS-PAGE. **e**, Plaquing assays of *E. coli* K12 F^+^ with either EV or optimized PD-MS2-3 expression vector and either EV or TrbD under an arabinose-inducible promoter induced with 0.2% arabinose and infected with 10-fold dilution series of T4 and MS2.

## Supplemental Tables

**Table S1:** Summary of selected hits and defense system identification.

**Table S2:** Summary of new defense systems cloned.

**Table S3:** HHpred-based domain predictions for new defense systems.

**Table S4:** SignalP 6.0 signal-peptide predictions for PD-MS2 proteins.

**Table S5:** DeepTMHMM topology predictions for PD-MS2 proteins.

**Table S6:** AlphaFold3 structural modeling.

**Table S7:** Foldseek structural homology searches (PDB100).

**Table S8:** Strains created.

**Table S9:** Plasmids created.

**Table S10:** Primers and synthetic gene fragments.

## Contributions

M.T.L. and S.D.M. designed the experiments and wrote the manuscript. S.D.M. constructed the libraries, engineered screening background, designed and implemented the screen, validated and analyzed screen hits, characterized screen hits by genetic experiments, strand-specific RT-qPCR, immunoblotting, and microscopy. S.D.M. and G.E.M. conducted immunoprecipitation and cloning.

## Acknowledgements

We are grateful for the gifts of bacterial strains and phages from the labs of Ryland Young and Michael Baym. We are grateful for the gift of α-TraA antibody from the lab of Peter Christie. We thank the Koch Institute’s Robert A. Swanson (1969) Biotechnology Center for technical support, specifically the proteomics core for conducting mass spectrometry and processing its data. We thank the MIT BioMicro Center for access to RT-qPCR capable thermocyclers and AATI Fragment Analyzer. This work was supported by a Damon Runyon Cancer Research Foundation Postdoctoral Fellowship from the Howard Hughes Medical Institute to S.D.M. and NIH grant R21AI181878 to M.T.L, who is an Investigator of the Howard Hughes Medical Institute.

