## Supplemental Figures for "Identification of bacterial defenses against RNA phages via prevention of viral genome injection"

### Figure S1

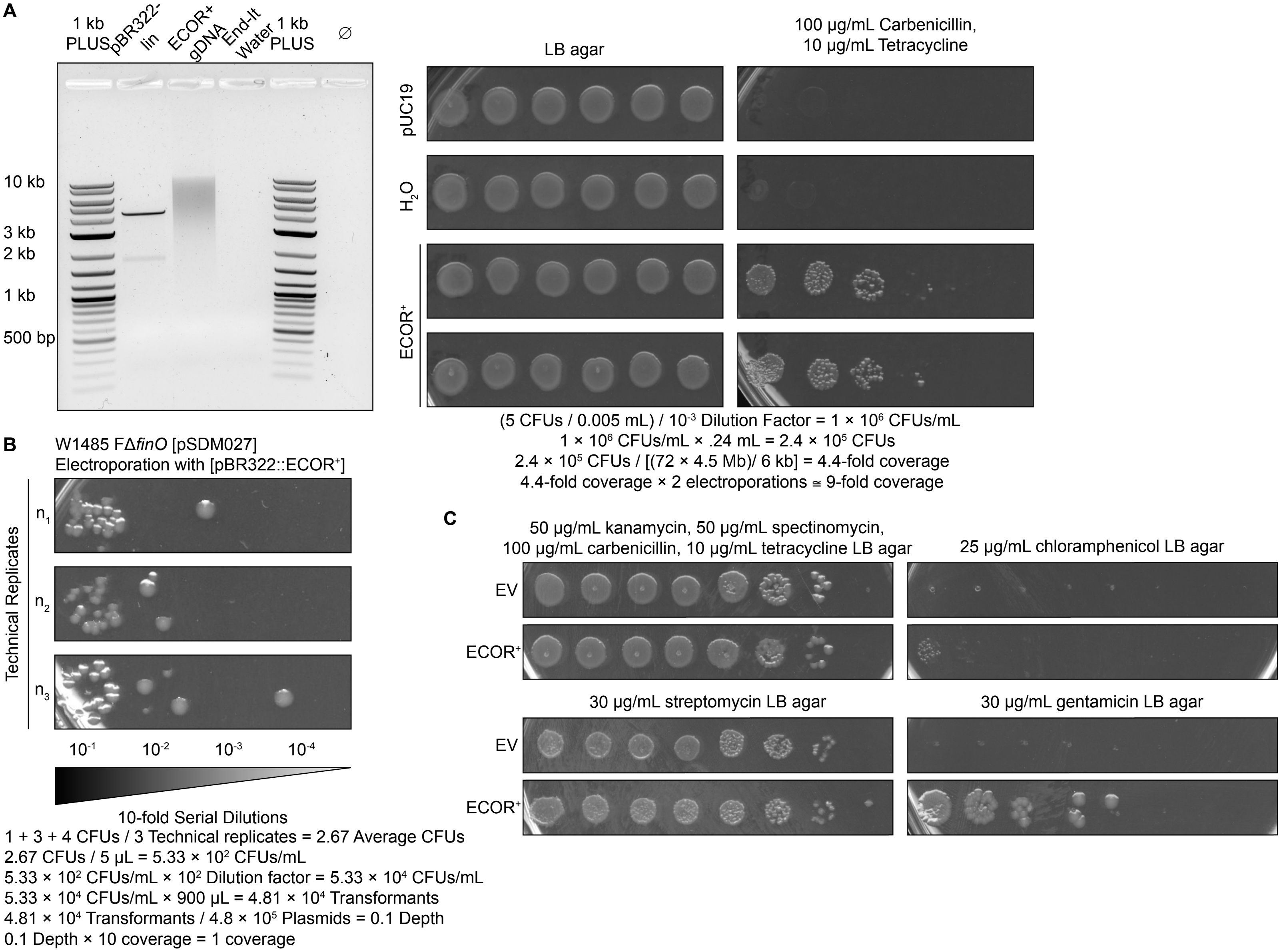

**A**
1 kb PLUS
pBR322-lin
ECOR+ gDNA
End-It Water
1 kb PLUS
∅
10 kb
3 kb
2 kb
1 kb
500 bp
LB agar
100 µg/mL Carbenicillin, 10 µg/mL Tetracycline
pUC19
$H_2O$
$ECOR^+$
(5 CFUs / 0.005 mL) / $10^{-3}$ Dilution Factor = $1 \times 10^6$ CFUs/mL
$1 \times 10^6$ CFUs/mL × .24 mL = $2.4 \times 10^5$ CFUs
$2.4 \times 10^5$ CFUs / [(72 × 4.5 Mb)/ 6 kb] = 4.4-fold coverage
4.4-fold coverage × 2 electroporations ≅ 9-fold coverage
**B**
W1485 FΔ*finO* [pSDM027]
Electroporation with [pBR322::$ECOR^+$]
Technical Replicates
$n_1$
$n_2$
$n_3$
$10^{-1}$
$10^{-2}$
$10^{-3}$
$10^{-4}$
10-fold Serial Dilutions
1 + 3 + 4 CFUs / 3 Technical replicates = 2.67 Average CFUs
2.67 CFUs / 5 µL = $5.33 \times 10^2$ CFUs/mL
$5.33 \times 10^2$ CFUs/mL × $10^2$ Dilution factor = $5.33 \times 10^4$ CFUs/mL
$5.33 \times 10^4$ CFUs/mL × 900 µL = $4.81 \times 10^4$ Transformants
$4.81 \times 10^4$ Transformants / $4.8 \times 10^5$ Plasmids = 0.1 Depth
0.1 Depth × 10 coverage = 1 coverage
**C**
50 µg/mL kanamycin, 50 µg/mL spectinomycin, 100 µg/mL carbenicillin, 10 µg/mL tetracycline LB agar
25 µg/mL chloramphenicol LB agar
EV
$ECOR^+$
30 µg/mL streptomycin LB agar
30 µg/mL gentamicin LB agar
EV
$ECOR^+$

### Figure S2

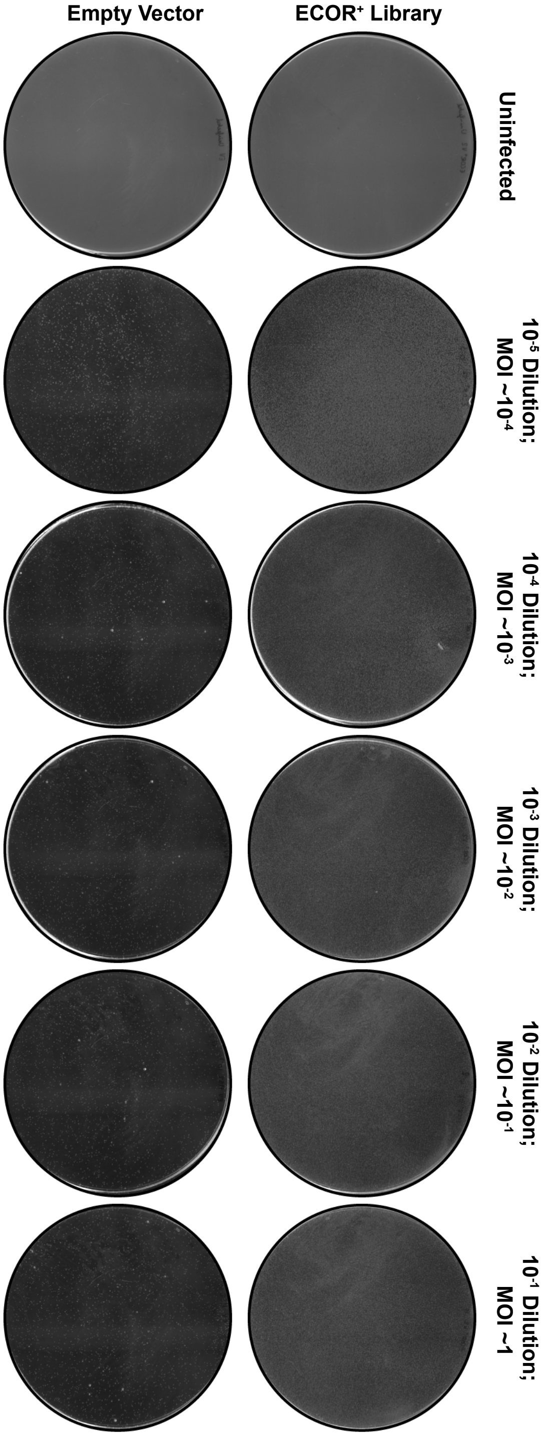

Empty Vector
ECOR$^+$ Library
Uninfected
$10^{-5}$ Dilution; MOI ~$10^{-4}$
$10^{-4}$ Dilution; MOI ~$10^{-3}$
$10^{-3}$ Dilution; MOI ~$10^{-2}$
$10^{-2}$ Dilution; MOI ~$10^{-1}$
$10^{-1}$ Dilution; MOI ~1

### Figure S3

**A**

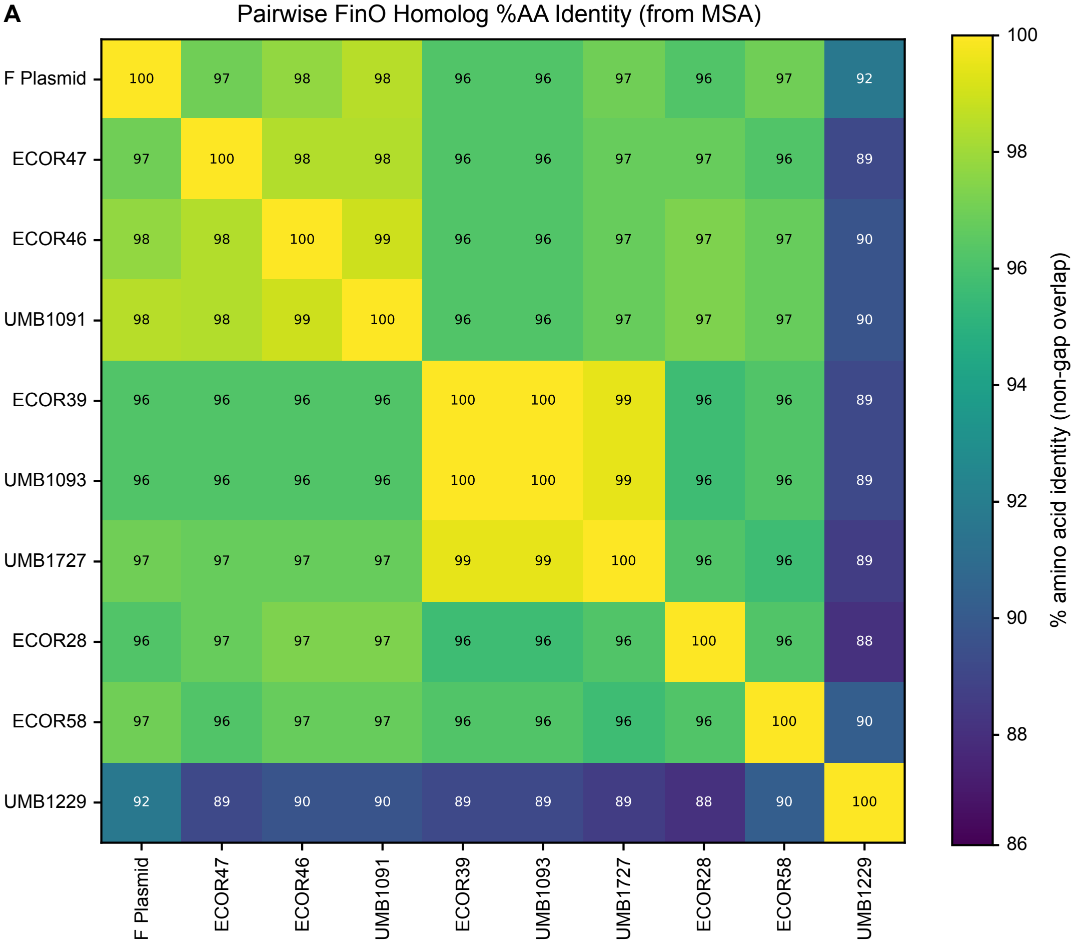

Pairwise FinO Homolog %AA Identity (from MSA)
F Plasmid 100 97 98 98 96 96 97 96 97 92
ECOR47 97 100 98 98 96 96 97 97 96 89
ECOR46 98 98 100 99 96 96 97 97 97 90
UMB1091 98 98 99 100 96 96 97 97 97 90
ECOR39 96 96 96 96 100 100 99 96 96 89
UMB1093 96 96 96 96 100 100 99 96 96 89
UMB1727 97 97 97 97 99 99 100 96 96 89
ECOR28 96 97 97 97 96 96 96 100 96 88
ECOR58 97 96 97 97 96 96 96 96 100 90
UMB1229 92 89 90 90 89 89 89 88 90 100
F Plasmid ECOR47 ECOR46 UMB1091 ECOR39 UMB1093 UMB1727 ECOR28 ECOR58 UMB1229
100
98
96
94
92
90
88
86
% amino acid identity (non-gap overlap)


**B**

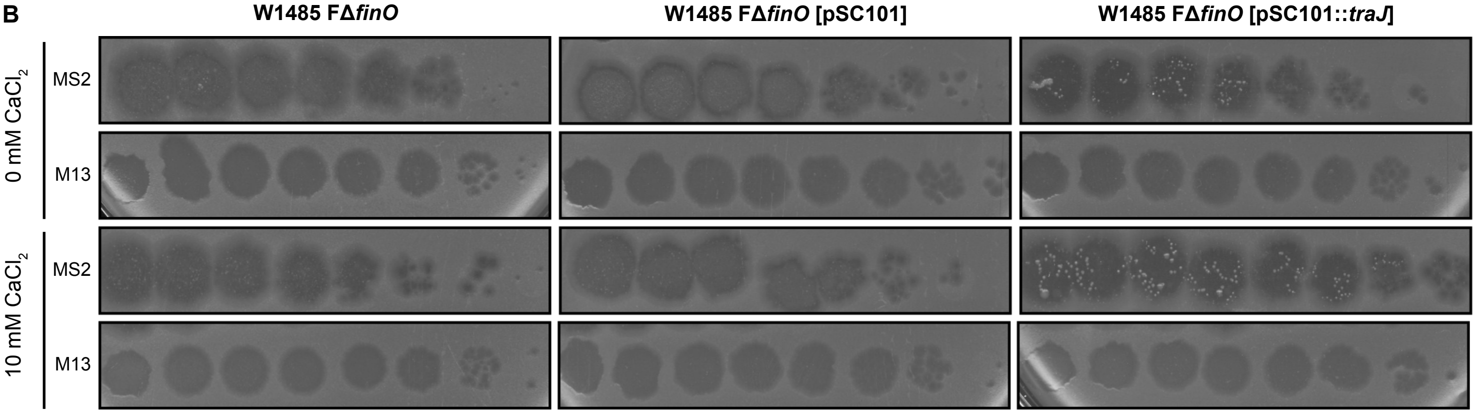

W1485 FΔ*finO*
W1485 FΔ*finO* [pSC101]
W1485 FΔ*finO* [pSC101::*traJ*]
0 mM $CaCl_2$
MS2
M13
10 mM $CaCl_2$
MS2
M13

### Figure S4

**A** **W1485 FΔfinO [pSDM027]**

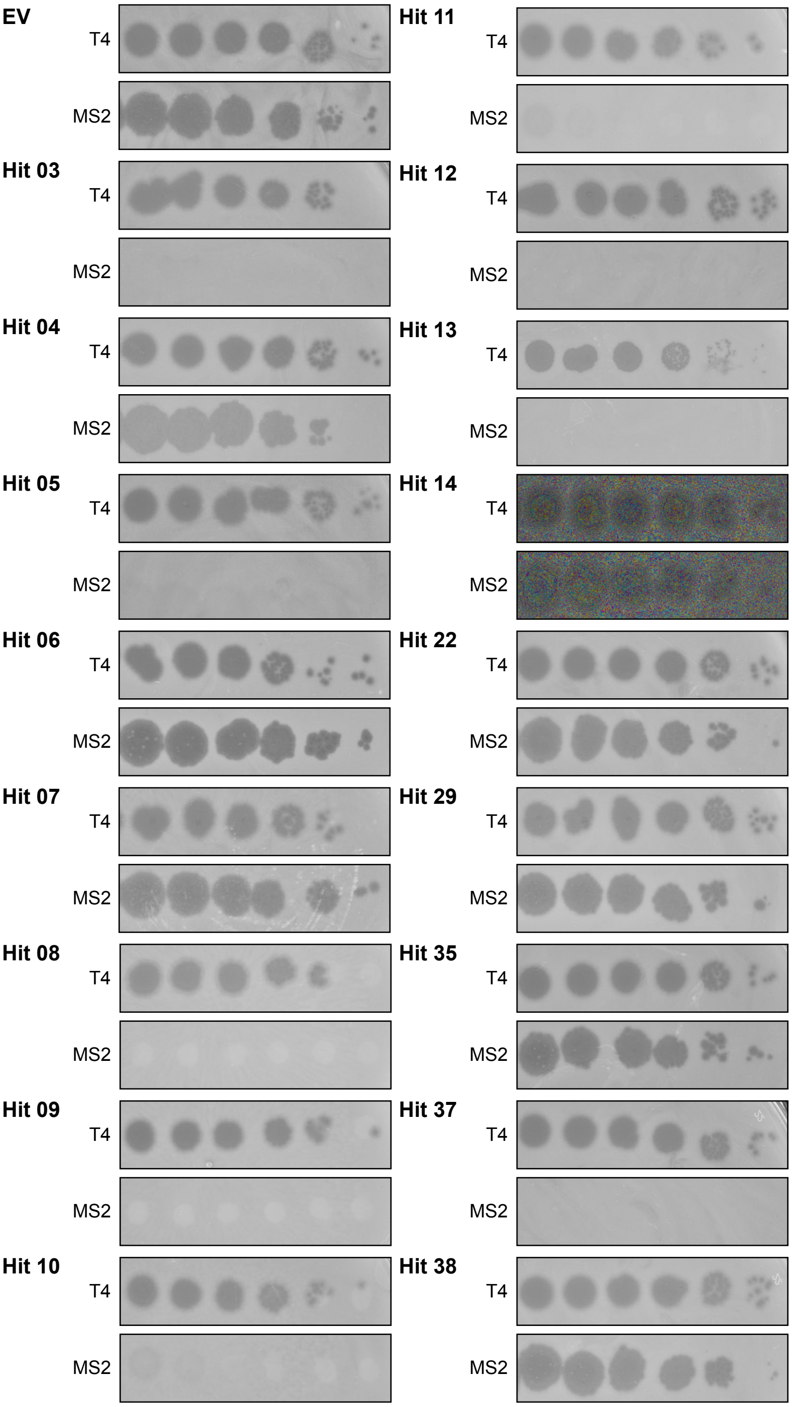


**B**

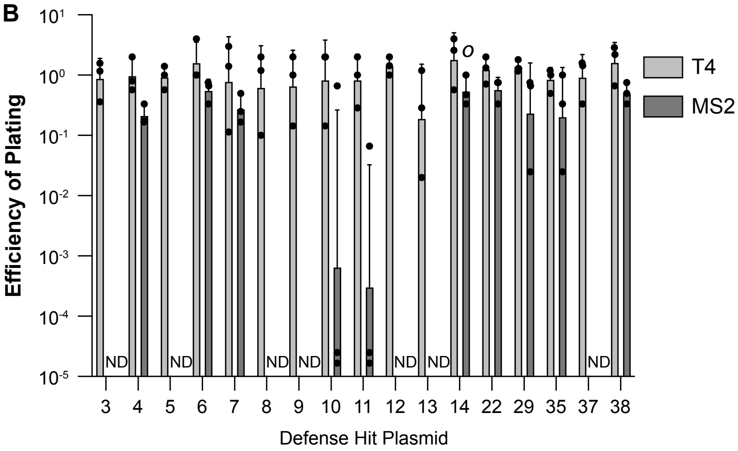

### Figure S5

**A**

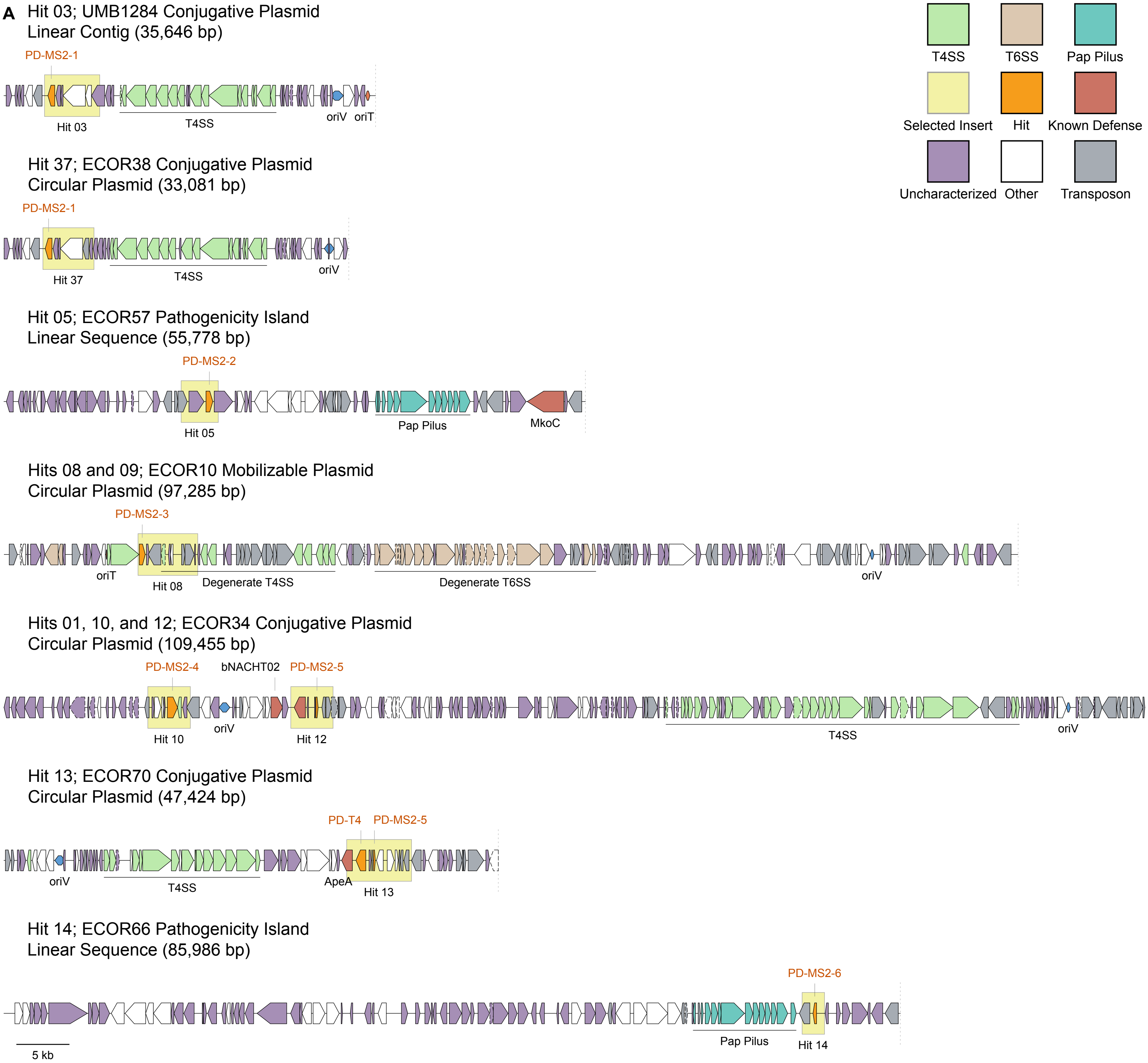

Hit 03; UMB1284 Conjugative Plasmid
Linear Contig (35,646 bp)
PD-MS2-1
Hit 03
T4SS
oriV
oriT
Hit 37; ECOR38 Conjugative Plasmid
Circular Plasmid (33,081 bp)
PD-MS2-1
Hit 37
T4SS
oriV
Hit 05; ECOR57 Pathogenicity Island
Linear Sequence (55,778 bp)
PD-MS2-2
Hit 05
Pap Pilus
MkoC
Hits 08 and 09; ECOR10 Mobilizable Plasmid
Circular Plasmid (97,285 bp)
PD-MS2-3
oriT
Hit 08
Degenerate T4SS
Degenerate T6SS
oriV
Hits 01, 10, and 12; ECOR34 Conjugative Plasmid
Circular Plasmid (109,455 bp)
PD-MS2-4
bNACHT02
PD-MS2-5
Hit 10
oriV
Hit 12
T4SS
oriV
Hit 13; ECOR70 Conjugative Plasmid
Circular Plasmid (47,424 bp)
PD-T4
PD-MS2-5
oriV
T4SS
ApeA
Hit 13
Hit 14; ECOR66 Pathogenicity Island
Linear Sequence (85,986 bp)
PD-MS2-6
Pap Pilus
Hit 14
5 kb
T4SS
T6SS
Pap Pilus
Selected Insert
Hit
Known Defense
Uncharacterized
Other
Transposon

### Figure S6

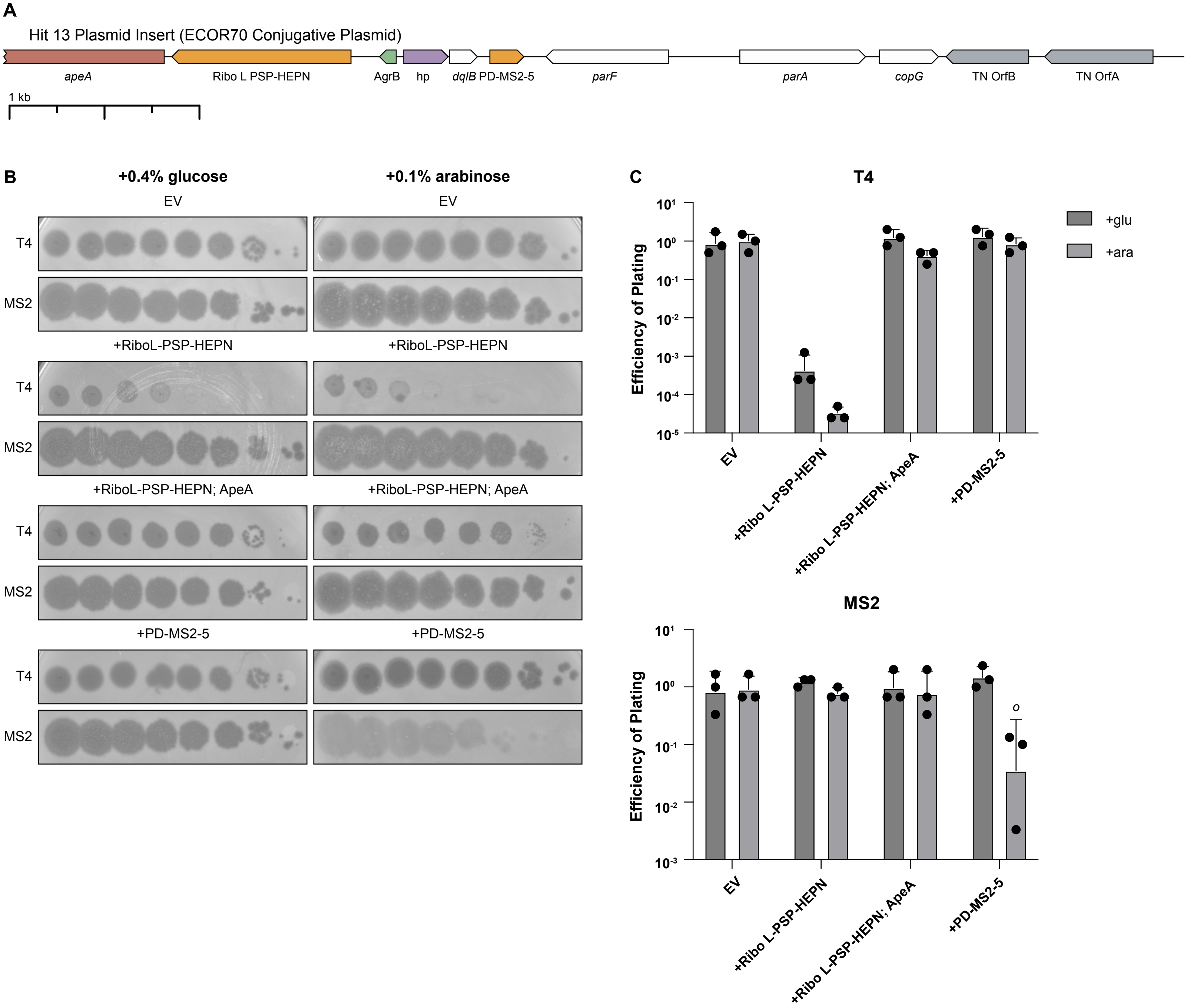

A
Hit 13 Plasmid Insert (ECOR70 Conjugative Plasmid)
apeA
Ribo L PSP-HEPN
AgrB
hp
dqlB
PD-MS2-5
parF
parA
copG
TN OrfB
TN OrfA
1 kb
B
+0.4% glucose
+0.1% arabinose
EV
EV
T4
MS2
+RiboL-PSP-HEPN
+RiboL-PSP-HEPN
T4
MS2
+RiboL-PSP-HEPN; ApeA
+RiboL-PSP-HEPN; ApeA
T4
MS2
+PD-MS2-5
+PD-MS2-5
T4
MS2
C
T4
Efficiency of Plating
$10^{1}$
$10^{0}$
$10^{-1}$
$10^{-2}$
$10^{-3}$
$10^{-4}$
$10^{-5}$
EV
+Ribo L-PSP-HEPN
+Ribo L-PSP-HEPN; ApeA
+PD-MS2-5
+glu
+ara
MS2
Efficiency of Plating
$10^{1}$
$10^{0}$
$10^{-1}$
$10^{-2}$
$10^{-3}$
o
EV
+Ribo L-PSP-HEPN
+Ribo L-PSP-HEPN; ApeA
+PD-MS2-5

### Figure S7

#### PD-MS2-1 (pTM = 0.78)

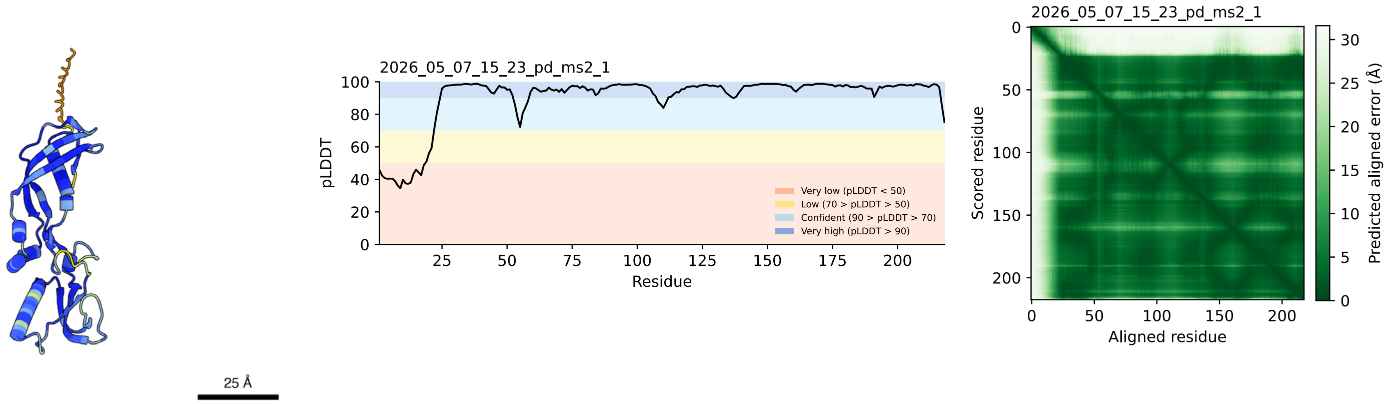



#### PD-MS2-2 (pTM = 0.90)

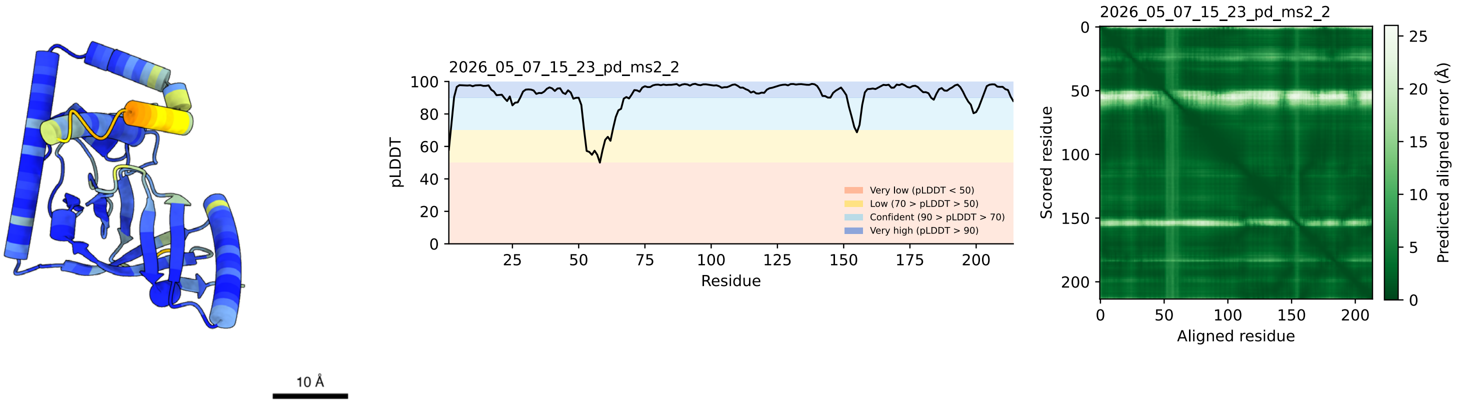



#### PD-MS2-3 (pTM = 0.88)

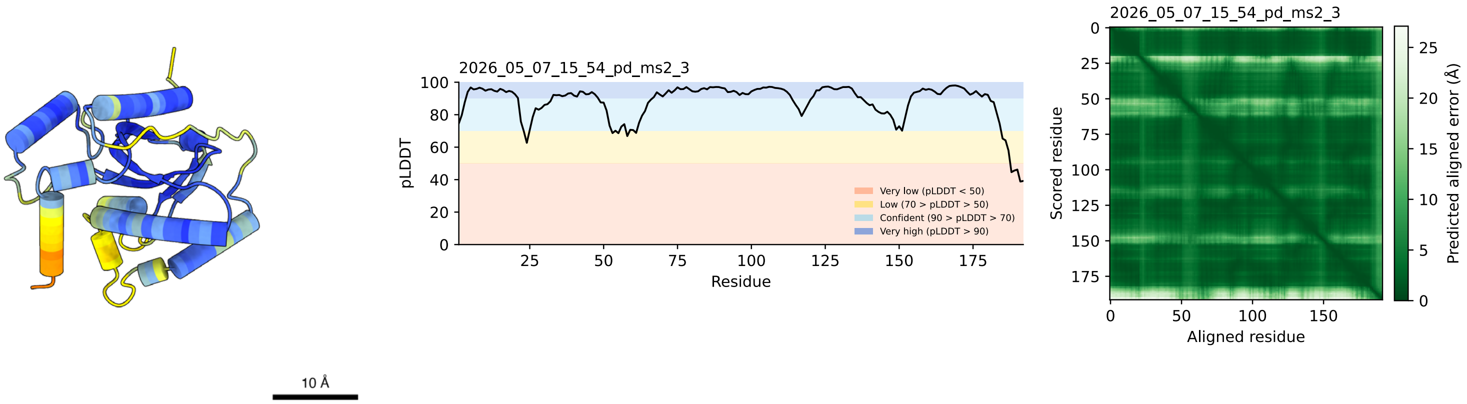



#### PD-MS2-4 (pTM = 0.85)

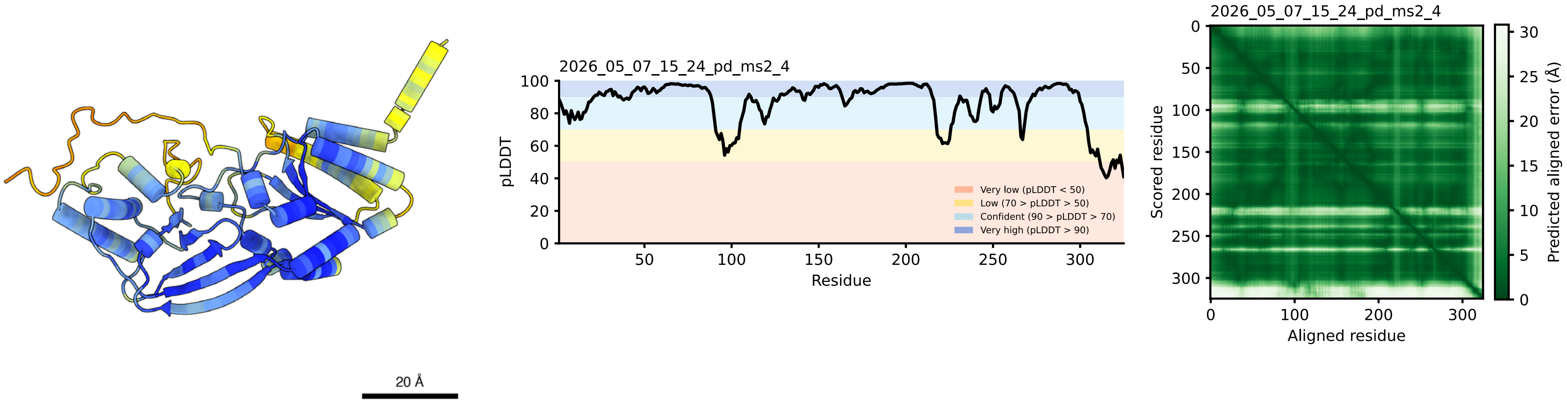

### Figure S7 (cont’d)

#### PD-MS2-5 (pTM = 0.37)

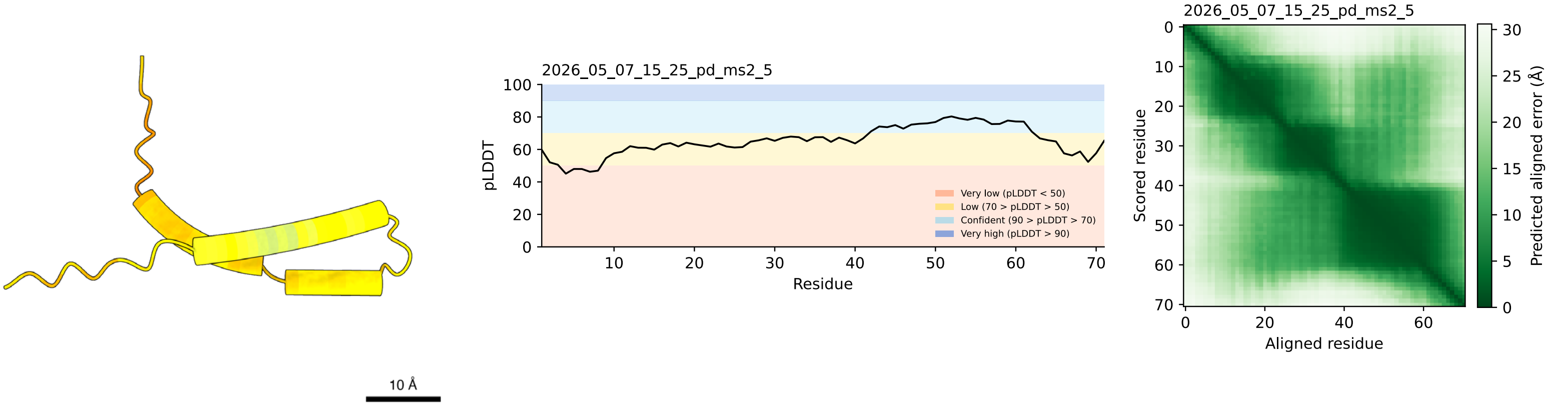



#### PD-MS2-6 (pTM = 0.72)

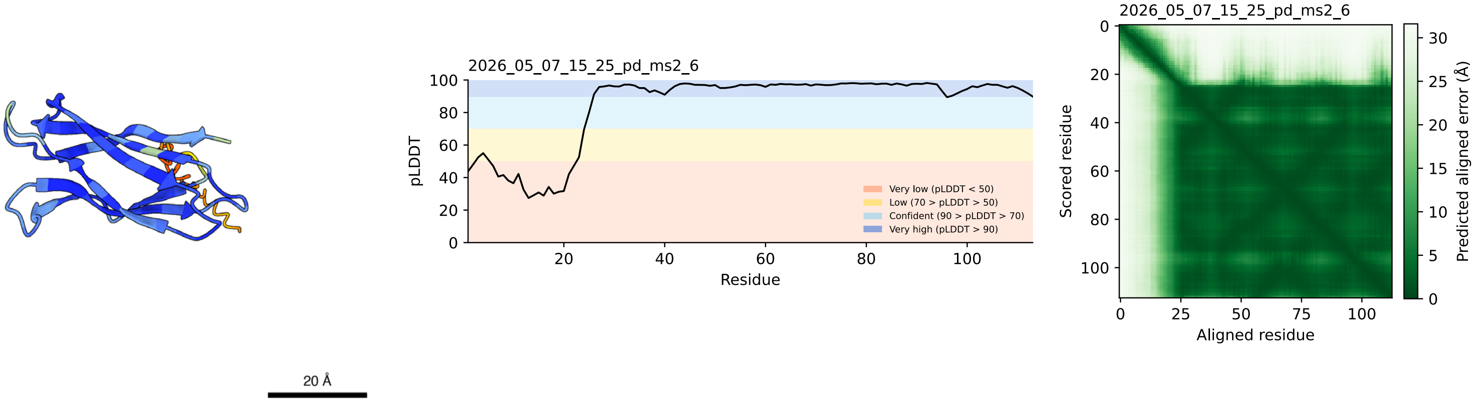

### Figure S8

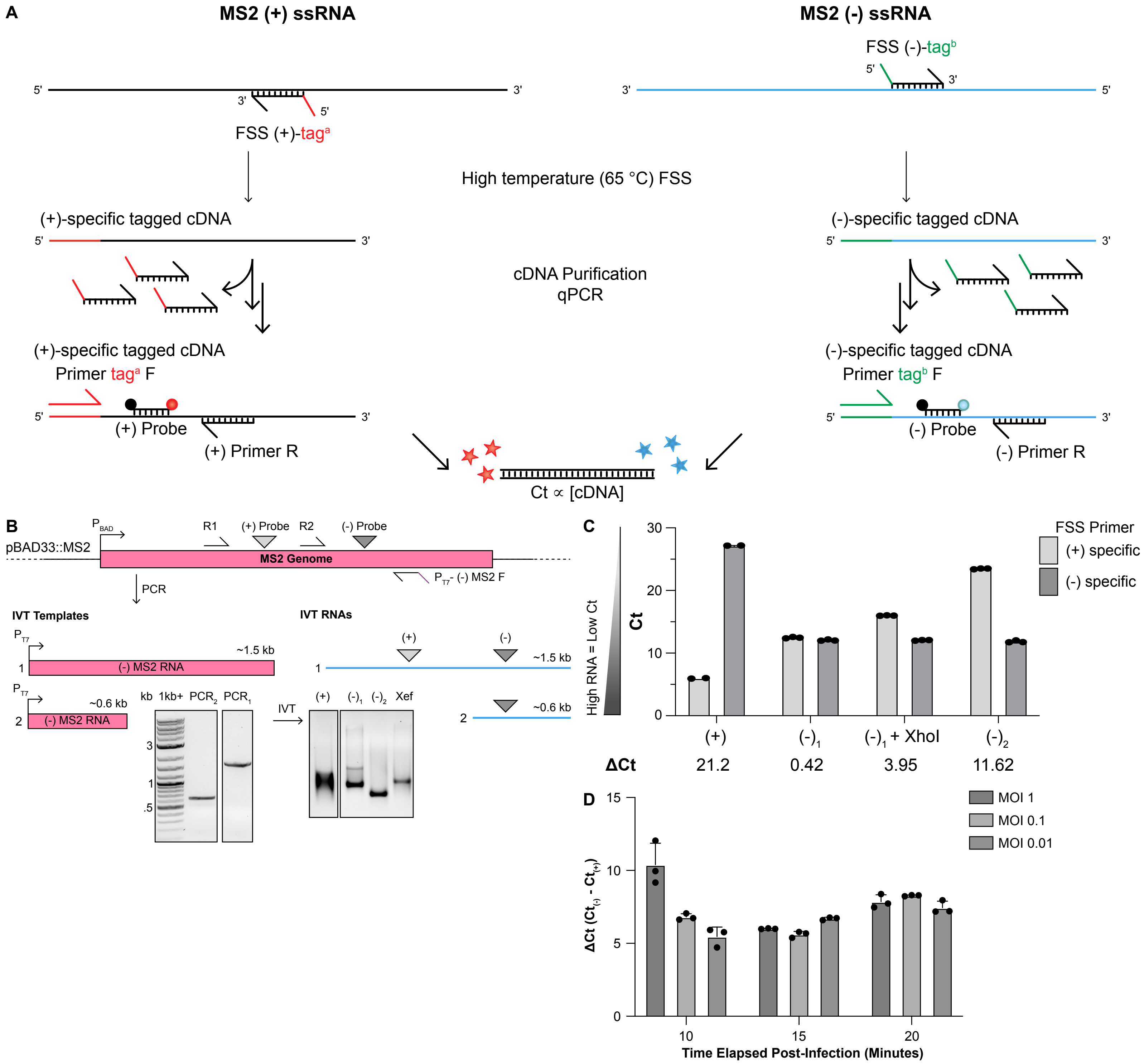


A
MS2 (+) ssRNA
MS2 (-) ssRNA
5'
3'
3'
5'
FSS (+)-tag$^a$
FSS (-)-tag$^b$
5'
3'
3'
5'
High temperature (65 °C) FSS
(+)-specific tagged cDNA
5'
3'
(-)-specific tagged cDNA
5'
3'
cDNA Purification
qPCR
(+)-specific tagged cDNA
Primer tag$^a$ F
5'
3'
(+) Probe
(+) Primer R
(-)-specific tagged cDNA
Primer tag$^b$ F
5'
3'
(-) Probe
(-) Primer R
Ct ∝ [cDNA]
B
pBAD33::MS2
$P_{BAD}$
R1
(+) Probe
R2
(-) Probe
MS2 Genome
$P_{T7}$- (-) MS2 F
PCR
IVT Templates
$P_{T7}$
~1.5 kb
1
(-) MS2 RNA
$P_{T7}$
~0.6 kb
2
(-) MS2 RNA
kb
1kb+
$PCR_2$
$PCR_1$
3
1
.5
IVT
IVT RNAs
(+)
(-)
~1.5 kb
1
~0.6 kb
2
(+)
$(-)_1$
$(-)_2$
Xef
C
High RNA = Low Ct
Ct
30
20
10
0
FSS Primer
(+) specific
(-) specific
(+)
$(-)_1$
$(-)_1$ + XhoI
$(-)_2$
ΔCt
21.2
0.42
3.95
11.62
D
ΔCt ($Ct_{(-)}$ - $Ct_{(+)}$)
15
10
5
0
MOI 1
MOI 0.1
MOI 0.01
10
15
20
Time Elapsed Post-Infection (Minutes)

### Figure S9

**A**

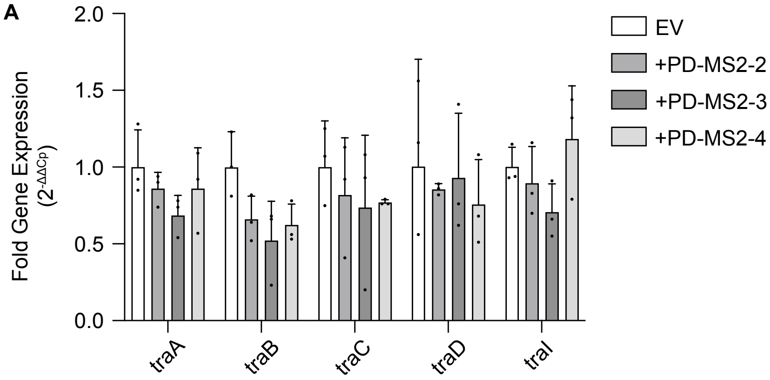


Fold Gene Expression
($2^{-\Delta\Delta Cp}$)
2.0
1.5
1.0
0.5
0.0
traA
traB
traC
traD
traI
EV
+PD-MS2-2
+PD-MS2-3
+PD-MS2-4

### Figure S10

**A**

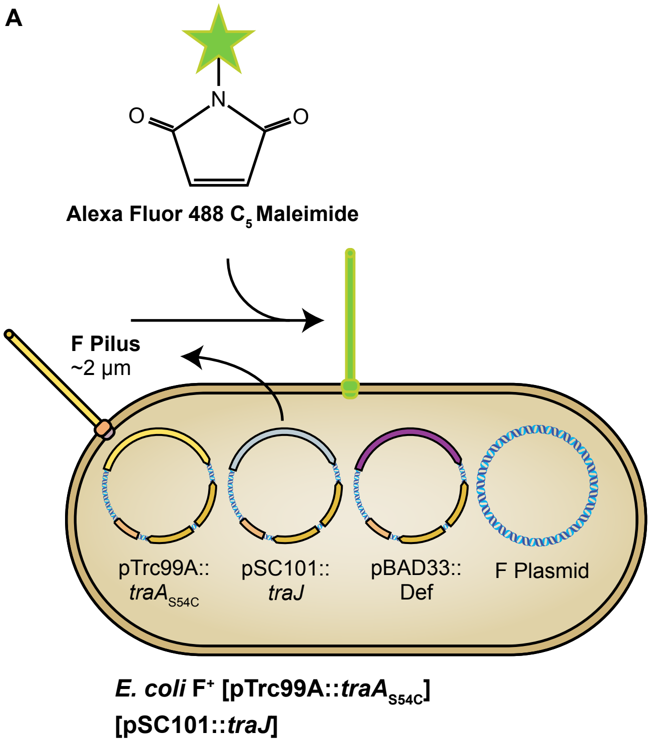


**B** ***E. coli* $F^+$ [pTrc99A::*traA*$_{S54C}$] [pSC101::*traJ*] +arabinose**

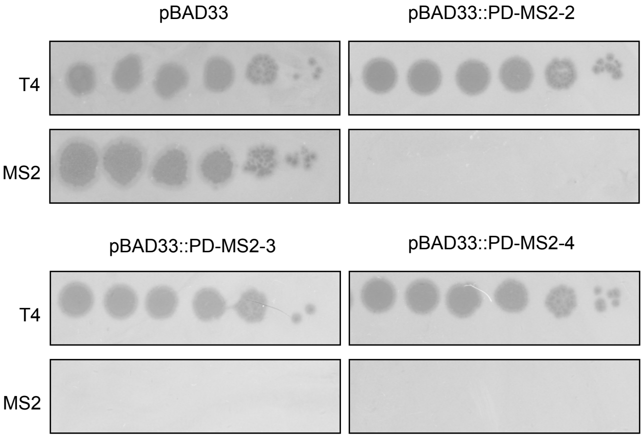


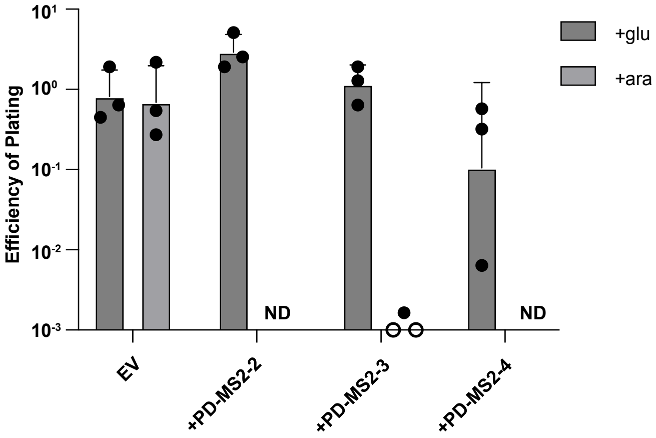

### Figure S11

**A**

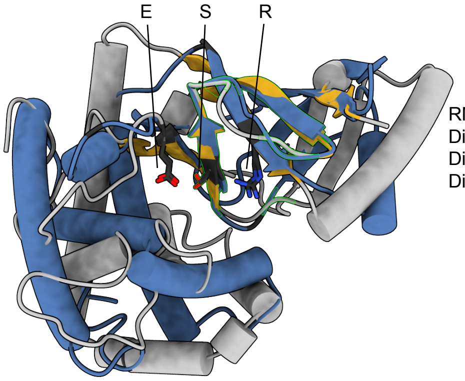


PD-MS2-2
Tre1 (6DRH)

RMSD residues 143-161: 0.914 Å
Distance R114 to R356 = 0.901 Å
Distance S148 to R381 = 0.617 Å
Distance E191 to E451 = 0.452 Å

**B**

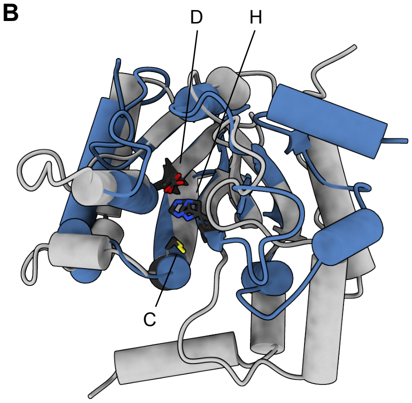


PD-MS2-3
SseI (4G2B)

RMSD residues 61-89: 1.168 Å
Distance C62 to C178 = 0.589 Å
Distance H120 to H216 = 0.617 Å
Distance D132 to D231 = 0.452 Å

### Figure S12

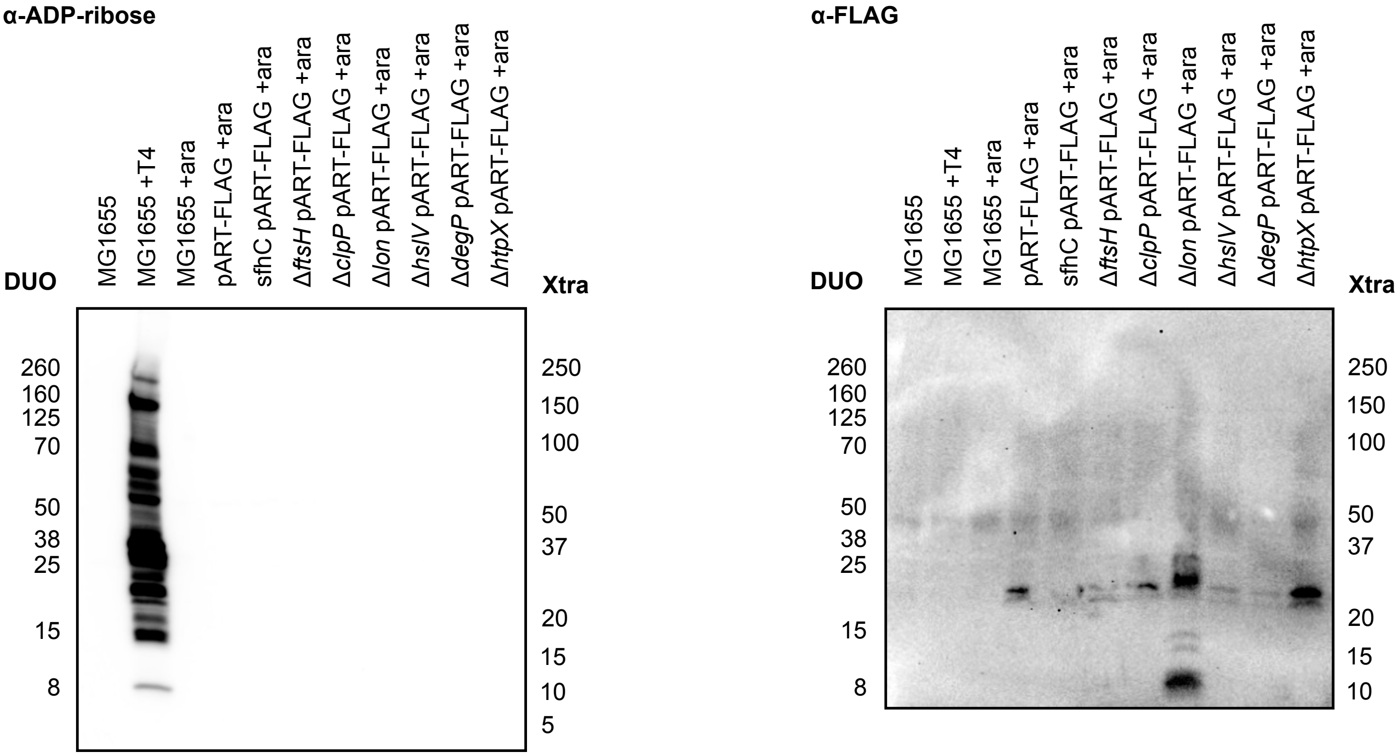

**α-ADP-ribose**
MG1655
MG1655 +T4
MG1655 +ara
pART-FLAG +ara
sfhC pART-FLAG +ara
Δ*ftsH* pART-FLAG +ara
Δ*clpP* pART-FLAG +ara
Δ*lon* pART-FLAG +ara
Δ*hslV* pART-FLAG +ara
Δ*degP* pART-FLAG +ara
Δ*htpX* pART-FLAG +ara
**DUO**
260
160
125
70
50
38
25
15
8
**Xtra**
250
150
100
50
37
20
15
10
5
**α-FLAG**
MG1655
MG1655 +T4
MG1655 +ara
pART-FLAG +ara
sfhC pART-FLAG +ara
Δ*ftsH* pART-FLAG +ara
Δ*clpP* pART-FLAG +ara
Δ*lon* pART-FLAG +ara
Δ*hslV* pART-FLAG +ara
Δ*degP* pART-FLAG +ara
Δ*htpX* pART-FLAG +ara
**DUO**
260
160
125
70
50
38
25
15
8
**Xtra**
250
150
100
50
37
20
15
10

### Figure S13

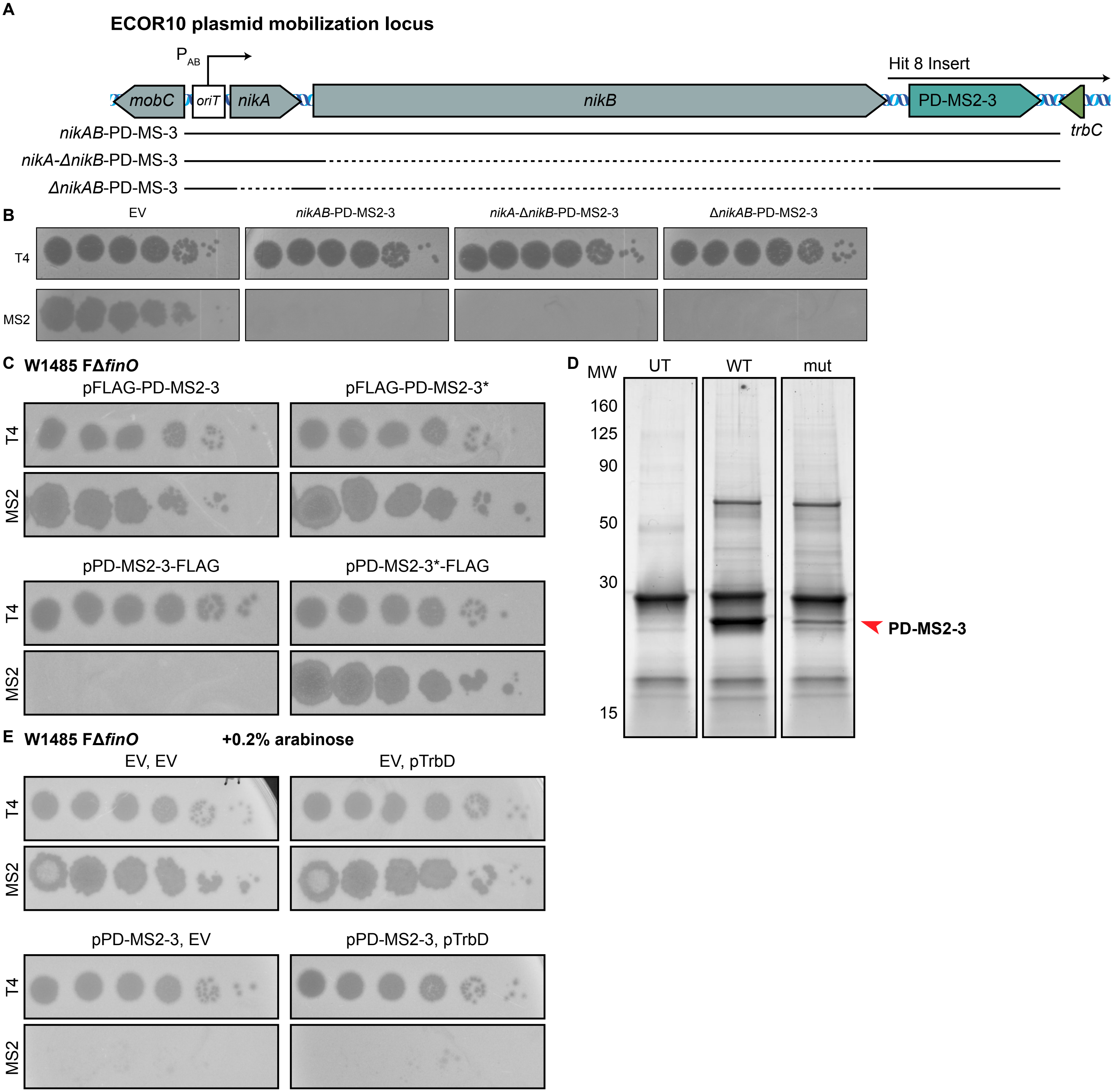

A
ECOR10 plasmid mobilization locus
$P_{AB}$
Hit 8 Insert
*mobC*
*oriT*
*nikA*
*nikB*
PD-MS2-3
*trbC*
*nikAB*-PD-MS-3
*nikA-ΔnikB*-PD-MS-3
*ΔnikAB*-PD-MS-3
B
EV
*nikAB*-PD-MS2-3
*nikA*-Δ*nikB*-PD-MS2-3
Δ*nikAB*-PD-MS2-3
T4
MS2
C
**W1485 FΔ*finO***
pFLAG-PD-MS2-3
pFLAG-PD-MS2-3*
T4
MS2
pPD-MS2-3-FLAG
pPD-MS2-3*-FLAG
T4
MS2
D
MW
UT
WT
mut
160
125
90
50
30
15
PD-MS2-3
E
**W1485 FΔ*finO***
+0.2% arabinose
EV, EV
EV, pTrbD
T4
MS2
pPD-MS2-3, EV
pPD-MS2-3, pTrbD
T4
MS2
